# Indirect genomic selection for deer-browse resistance in western redcedar using a heritable, stable foliar terpene composition trait

**DOI:** 10.64898/2026.12.29.777431

**Authors:** Tal J. Shalev, Justin G. A. Whitehill, Michael L. A. E. Easson, Chenyong Lang, Lise van der Merwe, Carol Ritland, Alvin D. Yanchuk, Omnia Gamal El-Dien, Joerg Bohlmann

**Affiliations:** Michael Smith Laboratories, The University of British Columbia, 2185 East Mall, Vancouver, BC V6T 1Z4, Canada; Department of Forestry and Environmental Resources, North Carolina State University, Campus Box 8008, Raleigh, NC 27695, USA; College of Biological and Food Engineering, Jilin University of Chemical Technology, No. 45, Chengde Street, Longtan District, Jilin 132022, China; British Columbia Ministry of Forests, PO Box 9049 Stn Prov Govt, Victoria, BC V8W 9E2, Canada; Pacific Forestry Centre, Natural Resources Canada, 506 Burnside Road West, Victoria, BC V8Z 1M5, Canada

**Keywords:** deer-browse, foliar terpenes, genomic selection, herbivore resistance, indirect selection, *Thuja plicata*, western redcedar

## Abstract

Deer-browse is a major cause of seedling damage and mortality in western redcedar (*Thuja plicata*), requiring costly physical protection in plantations. Browse resistance is challenging to select directly, as it depends on deer, site and year. Heritable foliar terpenes could serve as proxies for indirect genomic selection. We scored deer-browse on 4,516 trees in a field trial and measured foliar mono- and sesquiterpenes in the five least- and five most-browsed families. Screening ten compounds for heritability, browse association, and reproducibility, we built a composite trait (COMP) that contrasts β-elemene and sabinene with β-thujone. We estimated COMP genetic parameters in 1,116 field and greenhouse clones and predicted genomic breeding values for 2,966 next-generation seedlings. Browse had low heritability (*h*² = 0.12-0.18), whereas COMP was heritable (*h*² = 0.43-0.47) and stable across environments (type-B genetic correlation 0.81). Genomic predictions of COMP were accurate (0.54-0.62) and predicted the seedlings’ measured sabinene:β-thujone ratio (*r* = 0.20). COMP was genetically independent of height and wood extractives, and indices with COMP kept 57-86% of the height gain at equal genetic diversity. Restricting loss of α-thujone, which is negatively correlated with COMP, cost 19-29% of the COMP gain. Selection on COMP can outperform direct selection on browse at a genetic correlation above 0.51-0.65; our 10-family estimate (0.54) is uncertain, so selected trees should be tested in a browse trial. Terpene proxies can add chemical defense against deer to tree breeding while retaining most gain for growth and wood chemistry.

## 1. INTRODUCTION

Browse by ungulates, particularly deer, is one of the most widespread biotic constraints on forest regeneration and forest plantation management (Côté *et al*. 2004; Ramirez *et al*. 2018).Deer populations have increased and expanded their range in recent decades (Côté *et al*. 2004), and failure of palatable trees to regenerate under heavy browse is now common in temperate and boreal forests of North America, Europe, Asia and Oceania (Beguin *et al*. 2016). Across 433 published cases, wild ungulates had a negative effect on forest regeneration, structure or function in 70% of cases, and reduced regeneration abundance in 79% (Ramirez *et al*. 2018). In eastern North America, white-tailed deer (*Odocoileus virginianus*) have curtailed the regeneration of eastern hemlock (*Tsuga canadensis* (L.) Carrière), oaks (*Quercus* spp.) and northern white-cedar (*Thuja occidentalis* L.) (Rooney and Waller 2003), where northern white-cedar regeneration is unlikely to succeed without sustained reductions in deer density or physical protection (Rooney *et al*. 2002). Similar effects are reported for sika deer (*Cervus nippon*) in Japan (Takatsuki 2009) and introduced deer species in New Zealand (Wardle *et al*. 2001). In plantation forestry, browse delays establishment and lowers timber value (Gill 1992). In Sitka spruce (*Picea sitchensis* (Bong.) Carr.) stands in Great Britain, roe deer (*Capreolus capreolus*) browse reduced net present value from £523 to £97 per ha (Ward *et al*. 2004). In Oregon Coast Range planting trials, nearly all western redcedar (*Thuja plicata* Donn ex D. Don) seedlings were browsed by the third growing season, far more than Douglas-fir (*Pseudotsuga menziesii* (Mirbel) Franco) (Burney and Jacobs 2011).

Western redcedar is an economically and culturally important conifer of the Cupressaceae family in the Pacific Northwest of North America, contributing an estimated $1B annually to the economy of British Columbia alone (Gregory *et al*. 2018). Heavy browse by ungulates, particularly black-tailed deer (*Odocoileus hemionus columbianus*), is a significant driver of sapling loss in the early stage of western redcedar plantations (Martin and Baltzinger 2002; Stroh *et al*. 2008). Various strategies for management of deer-browse have been proposed. Physical barriers, such as fencing, plastic cones, and meshing, are established methods that come at a significant economic cost (Stein 1997; Henigman and Martinz 2001). Reducing palatability of western redcedar’s soft foliar tissue by way of selective breeding for foliar monoterpenes has been suggested and implemented to some degree with mixed results (Vourc’h *et al*. 2001, 2002a; Russell 2008).

Feeding experiments of food laced with different monoterpenes found that deer most strongly avoided thujone, the major monoterpene component of western redcedar foliage. However, the study did not discriminate between α- and β-thujone (Vourc’h *et al*. 2002a). Monoterpene compounds limit food intake in ungulates, likely to avoid consuming a threshold toxic dosage (Dziba and Provenza 2008). Kimball et al. (2012) found that captive deer preferred western redcedar with low foliar monoterpene concentrations, that plants were less likely to be browsed when in close proximity to plants that had been heavily browsed, and that the presence of non-preferred high-monoterpene western redcedar did not deter browse on nearby preferred low-terpene western redcedar. Thus, while resistance to deer-browse in western redcedar is a complex and multifaceted phenomenon, foliar monoterpene concentrations have a noticeable effect on feeding choice. However, these studies measured total monoterpenes or a mixture of thujones, so it remains unclear which foliar terpenes, or which balance among them, may serve as a significant deterrent to deer-browse.

Resistance to deer-browse is, however, difficult to select for directly. It can be scored only after trees have been exposed to deer in the field, and browse on a tree depends on deer density and behavior, on the site and year, and on neighboring plants (Kimball *et al*. 2012). Deer-browse resistance, as an ecological fitness trait, is also expected to have low heritability, so family rankings from a single site or year are imprecise (Price and Schluter 1991). When a target trait is difficult to measure or has low heritability, selection on a genetically correlated trait with higher heritability can give a larger response than direct selection (Falconer and Mackay 1996). Plant secondary metabolites are candidates for such proxy traits, since they can be measured early, in large numbers and under controlled conditions, and they are often heritable. In *Eucalyptus globulus*, genetic variation in resistance to the common brushtail possum (*Trichosurus vulpecula*) was linked to sideroxylonal, a heritable formylated phloroglucinol compound (O’Reilly-Wapstra *et al*. 2004), and in *E. tricarpa*, sideroxylonal had a narrow-sense heritability (*h*^2^) of 0.60, deterred insect herbivores, and was unrelated to growth (Andrew *et al*. 2007). In white spruce, genomic selection (GS) of needle acetophenones linked to spruce budworm resistance had high accuracy and null or weak genetic correlations with growth and wood traits (Beaulieu *et al*. 2020). To our knowledge, metabolite proxies have not been used for GS for resistance to deer or other mammalian browsers.

GS has been established as an approach for expediting selection for growth and wood property traits in forest trees (Grattapaglia 2022; Isik 2022), and has been successfully implemented in western redcedar to expedite selection for late-expressed wood chemistry traits implicated in heartwood rot resistance (Gamal El-Dien *et al*. 2022, 2024; Shalev *et al*. 2023). With GS, genome-wide markers (single nucleotide polymorphisms, SNPs) are used to infer accurate genomic relationships which capture the Mendelian sampling term in a training population of phenotyped and genotyped individuals (Meuwissen *et al*. 2001). Breeding values (BVs) can then be predicted for a target population of genotyped individuals with no measured phenotype. Selections can be made for genotyped trees at the seedling stage, effectively accelerating the selection process by up to a few decades for some late-expressed traits (Grattapaglia 2017, 2022). While many forest trees require predictions to be made within families to maintain reasonable accuracy (Grattapaglia 2022; Duarte *et al*. 2024), GS has been shown to capture the extensive linkage disequilibrium (LD) across the western redcedar genome, allowing for the extension of accurate predictions to partially related and even unrelated trees (Shalev *et al*. 2022; Gamal El-Dien *et al*. 2024).

In this study, we asked whether stable, heritable foliar terpenes can serve as proxies for indirect GS for deer-browse resistance in western redcedar. Our specific questions were: 1) Which foliar mono- and sesquiterpenes may be associated with deer-browse resistance in a controlled field trial? 2) Is a composite chemical trait oriented toward reduced browse heritable, stable across environments and tree ages, and predictable with GS in the next breeding cycle? 3) Is there a cost for selection on this trait in terms of genetic gain for growth, wood chemistry, and for other foliar terpenes, when individuals and their optimal contributions are selected from a target population?

## 2. MATERIALS AND METHODS

### 2.1 Nimpkish field browse trial population

To assess deer-browse preference of natural populations of black-tailed deer, a trial was established in 2017 near Nimpkish Lake on Vancouver Island, BC (50°14′45″ N, 126°47′15″ W). The trial location was divided into East and West sites by a forest access road. The West site was subdivided into six replicates (Rep 1-6) on a 39×49 grid, while the East site was subdivided into five replicates (Rep 7-11) on an 88×41 grid. Each replicate contained one column each of four test stock types and four or five columns of a control stock type (Supplementary material: Figure S1). The layout was established with row and column pairs running perpendicular to plot contours so that deer would be more likely to cross the plots and browse from each pair. In total, 5,017 trees were planted across the two sites.

### 2.2 Deer-browse score and family performance

Deer-browse was scored across all trees in both 2018 and 2019 as an integer from 1 to 3, with 1 representing no or light browse and 3 representing heavy browse (Figure 1). Deer-browse score BVs were predicted from the model:

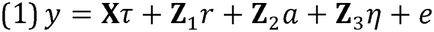

**Figure 1.**
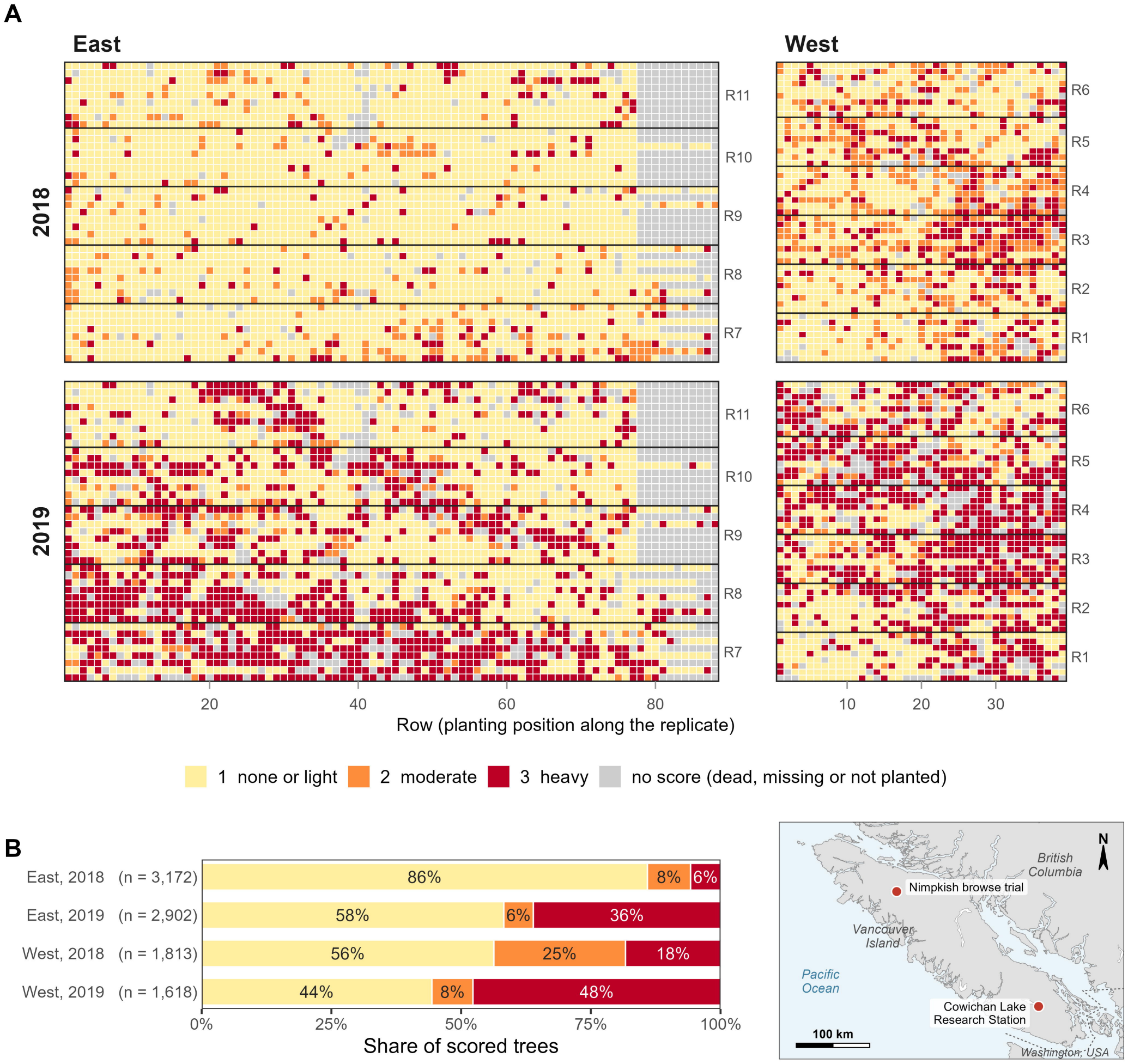
Deer-browse across two sites and two years in the Nimpkish trial. Deer-browse score of each planting position in the Nimpkish trial, (**A**) by site and year and (**B**) as the share of scored trees in each class. Score 1 = none or light, 2 = moderate, 3 = heavy; grey = no score (dead, missing or not planted). Black outlines = replicates (East R7-R11, West R1-R6). Heavy browsing increased from 2018 to 2019 at both sites. Inset: location of the Nimpkish browse trial and of Cowichan Lake Research Station (training population) on Vancouver Island, British Columbia (Figure S1). Map lines delineate study areas and do not necessarily depict accepted national boundaries.

Where *y* is a vector of cumulative browse scores measured over 2018 and 2019 (range 2-6), τ is a vector of fixed effects including stock type, tree height in 2019, and site; *r* is a vector of the random effect of replicate, *a* is a vector of additive genetic effects; η is a vector of the random effect of independent, non-spatial residual variance estimated separately for each site, and *e* is a vector of spatially correlated residuals (first-order autoregressive along rows and columns, in each site). **X** and **Z**_1-3_ are design matrices relating observations to fixed effects and random effects, respectively. Further detail on the assumptions and distributions of random effects in each numbered model can be found in Methods S1, Table S1. Eight trees of 1+ cutting stock type, which were first-generation (F1) offspring selected for high monoterpene content in the greenhouse and planted as rooted cuttings at 1 year of age, were selected for each of the top and bottom five families for deer-browse score BVs to find association of foliar mono- and sesquiterpenes with deer-browse preference (hereafter, Nimpkish population) (Table 1; Table S2).

**Table 1.** The five study populations: genotypes, samples, sampling and design factors.

| **Population (purpose)** | **Genotypes** | **Samples after QC** | **Age at sampling** | **Tissue** | **Sampling date** | **GC-MS run window** | **Design factors** |
|---|---|---|---|---|---|---|---|
| Nimpkish full browse trial<br>(browse phenotypes; breeding values) | 54 families (2,479 trees) + control seedlot (2,538 trees)<sup>*</sup> | 4,516 trees with a cumulative browse score (2018: 4,985; 2019: 4,520) | Planted Apr 2017 as 1+ and 2+ stock; scored after the 1<sup>st</sup> and 2<sup>nd</sup> field seasons | NA (whole-tree browse score) | 2018 and 2019 | NA | 2 sites; 11 replicates in site; 4 stock types + control; single-tree plots; AR1 × AR1 row - column residual per site; height covariate |
| Nimpkish population<br>(compound selection) | 10 full-sib families (5 most, 5 least browsed; 2 selfed); each tree is its own genotype | 77 trees (80 sampled; 1 without chemistry; 2 outliers) | 1+0 rooted cuttings planted 2017; ~4 y from rooting at sampling | Apical shoot, ~5 cm | Mar 2020 | 10-18 Jul 2024 (6 run dates) | Site (East, West) as a fixed block; pedigree animal model with *F* as a fixed covariate; 42 East / 35 West trees |
| Field population<br>(training; clonal) | 1,069 clones (1,059 genotyped)<sup>†</sup> | 1,069 (1,097 analyzed; 28 removed) | ~9 y from rooting: cuttings Nov 2014 from ~15 yo ortets, planted 2017 | Apical shoot, ~5 cm | Feb 2023 | 19 Jun - 22 Sep 2023 (45 run dates) | 5 beds of 4 rows (20 rows) × 190 columns; 1 ramet per clone; model (3): run date, column (linear), bed |
| Greenhouse population<br>(training; clonal) | 1,096 clones (1,084 genotyped)† | 1,096 (1,110 analyzed; 14 removed) | ~1 yo rooted cuttings (set Feb 2022) | Apical shoot, ~5 cm | Feb 2023 | 20 Oct 2023 - 21 Mar 2024 (42 run dates) | 6 sections, 102 styroblocks; model (3): run date, section, collection bag |
| Target population<br>(prediction; validation) | 2,966 genotyped seedlings in 168 full-sib families<sup>‡</sup> | No new chemistry; 2,963 with GC-FID foliar monoterpene data | 1 yo seedlings, glasshouse | Apical shoot, ~5 cm | Apr 2019 | GC-FID (Gamal El-Dien *et al.* 2022, 2024) | GEBVs from model (3) |

QC, quality control: samples with a robust \|*z*\| > 6 for the log-share of any candidate compound or for the log total signal were removed. *F*, inbreeding coefficient. Model (3), the design terms of the GBLUP fitted to all chemistry traits (Table S7). NA, not applicable.
\* Details in Table S1 and Figure S1. Browse was scored from 1 to 3 in each year; the trait is the sum of the two scores (2-6).
† 1,037 clones were sampled in both the field and the greenhouse (1,027 genotyped); 1,116 genotyped clones in total.
‡ Gamal El-Dien *et al.* (2024). The foliar monoterpenes of the seedlings were measured by GC-FID (32 monoterpenes, µg/g dry foliar weight), and were used only for validation (Section 2.12).

To test the stability of the browse ranking, we fitted model (1) to each year and to each site separately and correlated the family BVs between years (2018 vs 2019) and between sites (East vs West). Because the ten best and worst families came from the two tails of the BV distribution, we corrected the family-level browse correlations for extreme-group sampling (Thorndike Case II), using the SD of family BVs in the 80 samples from the 10 selected and the 32 eligible families (Thorndike 1949).

### 2.3 Genomic selection training and target populations

The establishment, phenotyping, and genotyping of the GS training and target populations has been described previously (Gamal El-Dien *et al*. 2022, 2024; Shalev *et al*. 2023). The original training population comprised 1,520 trees sampled from a 1^st^ breeding cycle/1^st^ generation polycross progeny trial established by the BC Ministry of Forests in 2000 at three sites across BC (Figure 1 in Gamal El-Dien et al. 2022). DNA was extracted from these trees and they were genotyped for SNPs as described in Shalev et al. (2022) and Gamal El-Dien et al. (2024). Briefly, 51,638 SNPs with average mean depth of 31× targeting genic and nongenic regions were called. After filtering, 44,725 SNPs remained. Additional SNP genotyping and filtering details are in Methods S2.

For this study, 1,354 rooted cuttings of the original training population (∼15 years old) were taken in November 2014, set in containers, then planted in a common garden field site (hereafter, field population) in spring 2017 at Cowichan Lake Research Station (CLRS), Mesachie Lake, BC. In February 2022, rooted cuttings were taken from these cloned trees and set in styroblocks in a greenhouse at CLRS (hereafter, greenhouse population). The field population was planted in 20 rows (five beds of four rows) and 190 columns, with each set of four rows separated into different planting beds and approximately three ramets per clone planted across the site. The greenhouse population was set in styroblocks divided across six sections (approximately 220 clone IDs in each of five sections and 22 in the sixth), and 7 ramets per clone ID. For both the field and greenhouse populations, one ramet per clone was taken for metabolite extraction and analysis.

The target population used for prediction of breeding values and optimal contribution selection was previously described in Gamal El-Dien et al. (2024). Briefly, this population comprised 2,966 second breeding cycle trees from 168 full-sibling (FS) families. These trees shared 26 polycross maternal parents with the training population, as well as 68 additional parents backward selected for growth and wood traits, crossed in a FS diallel mating design. Target seedlings were phenotyped for foliar monoterpenes in a greenhouse at age 1 year with an earlier method (Gamal El-Dien *et al*. 2024). Foliar terpenes of the target seedlings, as of the training ortets (Gamal El-Dien *et al*. 2022), were analyzed by gas chromatography with flame ionization detection (GC-FID) at the Glynn Road Analytical Chemistry Lab (32 monoterpenes, µg/g dry foliar weight) and β-elemene was not identified or quantified. We used the seedling data only for independent validation in the target population (Section 2.12).

### 2.4 Tissue sampling for terpene extraction

Foliar tissue was sampled from the top and bottom five selected families (*n* = 80 trees) from the Nimpkish population in March of 2020. In brief, foliage from the apical bud approximately 5 cm in length was harvested by cutting, transferred into plastic cryovials and immediately placed on dry ice. Foliar tissue was collected in February 2023 from 1,097 9-year-old trees from the field population and 1,110 1-year-old rooted cuttings (meristem age ≈ 23 yo for both) from the greenhouse population. Samples were transported on dry ice to the University of British Columbia in Vancouver, BC. Samples were then stored at −80 °C before metabolite extraction and analysis.

### 2.5 Mono- and sesquiterpene extraction

Foliage samples were ground in liquid nitrogen using a mortar and pestle. For each sample, 50 mg of ground tissue was placed in a 1.5 mL glass vial for extraction with 500 µL tert-butyl-methyl-ether (tBME) containing 250 µM of isobutylbenzene (IBB) as internal standard. Samples were left to shake at 200 rpm at room temperature overnight, centrifuged at 4,300 × *g*, and 100 µL of the extract was taken for mono- and sesquiterpene analysis, placed in a fresh glass vial, and 25 µL of 0.1 M ammonium carbonate buffer pH 8.0 was added to the vial and vortexed. Samples were then centrifuged at 4,300 × g for 5 minutes to aid in phase separation. 50 µL of the top organic layer was taken for analysis by gas chromatography-mass spectrometry (GC-MS). GC-MS analysis was performed on an Agilent 7890A GC and Agilent 7000A triple quad system (Agilent Technologies, USA). Injections were done in pulsed splitless mode with inlet temperature at 250°C and helium as a carrier gas. Metabolites were separated on a DB-5MS column (30 m × 0.25 mm × 0.25 µm) as described by Robert et al. (2010).

### 2.6 Processing of GC-MS data

GC-MS analysis was carried out over the period of June 2023 to March 2024 for field and greenhouse samples; Nimpkish samples were analyzed in July 2024. To ensure chromatogram retention normalization over a large number of samples, after every 100 samples a C7-C30 saturated alkane standard (Sigma-Aldrich, Burlington MA) was injected to serve as the Kovats index for the given 100 samples. GC-MS data were first converted to ABF files and data sets of 100 samples were analyzed on MS-DIAL 4 software (Tsugawa *et al*. 2020). Peak lists were exported over multiple sample batches and retention times of peaks were converted to the corresponding Kovats retention index to the nearest whole Kovats number. Peaks having the same Kovats number were pooled for each peak in each sample, thus generating a Kovats index chromatographic fingerprint for each sample. Kovats peak index numbers were compared to authentic standards run coincident with Kovats index samples. Peaks were identified based on index and confirmed by MS fragmentation using NIST databases (https://chemdata.nist.gov). A subset of the samples was analyzed in the order their tissue was collected; thus, GC-MS run date was fitted as a random effect in model (3). All peak data were normalized to IBB internal standard. Finally, all peaks were cross-referenced with averaged chromatograms and any incorrectly split peaks were merged where necessary.

### 2.7 Identifying peaks associated with deer-browse preference

Kovats index was used to ensure common identity of each peak across samples and populations. To adjust for different tissue mass used in each population, we took the log-share of each peak measurement:

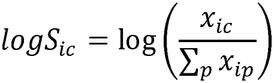

Where *x*_ic_ is the peak value of compound *c* for sample *i* and ∑_p_ *x*_ip_ is the total retained signal in sample *i*, summed over all retained mono- and sesquiterpene peaks in the sample (291, 138, and 146 peaks in the Nimpkish, field, and greenhouse data, respectively; Table S3).

We isolated peaks that were identified and indexed by Kovats index in all three of our study groups (Nimpkish, field, and greenhouse). Outlier samples were removed using a population-specific median absolute deviation (MAD) screen with |z| > 6 on log-share of each candidate compound and log total signal. Only peaks with a measured value for each sample in each population and with either a known or putative identity were retained, resulting in nine compounds associated with a known monoterpene standard (Metabolomics Standard Initiative (MSI) level 1) and a putative sesquiterpene, identified as β-elemene (MSI level 2) (Table S3). After outlier removal, 77, 1,069, and 1,096 trees remained in the Nimpkish, field, and greenhouse populations, respectively.

To test whether the main genetic correlations depend on the log-share scale, we refitted them with each trait defined as an additive log-ratio to either α-pinene or limonene, as a centered log-ratio over the 10 selected compounds, as an amount and a log amount, and on an independent data set of foliar monoterpene concentrations measured on the ortets of the training population (Methods S3).

### 2.8 Building a composite terpene trait

To identify associations between foliar mono- and sesquiterpene content and deer-browse preference, we asked three questions for each compound: 1) Is it heritable? 2) Does it track browse? 3) Is it reproducible across environments? Due to the small sample size of the Nimpkish population, we used the measured deer-browse scores to indirectly select a panel of compounds associated with reduced deer-browse preference, which was then used to build a composite “chemical defense” trait (hereafter, COMP) which (a) can be measured on every tree in the training population; (b) returns the same response when a genotype is measured in different environments; and (c) is sign-oriented so that a higher score indicates less browse in the Nimpkish families (Figure 2). The following steps address these three questions:

1. Narrow-sense heritability (*h*^2^) was estimated using a pedigree animal model fitted with REML in ASReml-R 4.2 (Butler *et al*. 2017):

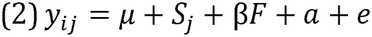

Where *y* is the log-share for the *i*th tree at the *j*th site, *S_j_* and *F* are the fixed effects of site and inbreeding coefficient, respectively, *a* is the random genetic effect from pedigree, and *e* is the vector of residuals (Methods S1). Each family was removed in turn and *h*^2^ re-estimated on the other nine; the minimum of the ten estimates (*h*^2^_LOFO_) was retained to reduce the outsized impact of any single family.
2. For each compound, we correlated site-adjusted family-mean log-share against the family-level deer-browse BV (family mean of individual-tree BVs, BLUP; model [1]). Since deer-browse score increases with damage, a compound’s sign was oriented toward resistance as the opposite of its correlation with BV. We assessed browse reliability from the mid-parent BV from the prediction error covariances of the parent BVs (mean = 0.746 [0.618-0.892]; Table S2). We also tested the browse association of COMP, of total terpene content (log of the total retained signal) and of each candidate compound between and within families, and of the ten compounds together (Methods S4, Table S4). Between families, we also used the family BVs of model (1) fitted to each site alone. Within families, we also used the raw cumulative browse score and height growth from 2018 to 2019, because model (1) adjusts browse for tree height in 2019.
3. For each compound, log-share was computed separately within the field and greenhouse populations, the mean log-share for each processing run date was subtracted, and the Spearman correlation between field and greenhouse log-share was computed over the 1,037 genotypes sampled in both trials. This cross-environment correlation reflects both genotype × environment (G × E) interaction and measurement error, thus serving as a conservative test of whether a compound behaves consistently across the two training populations, independent of any browse association.

**Figure 2.**
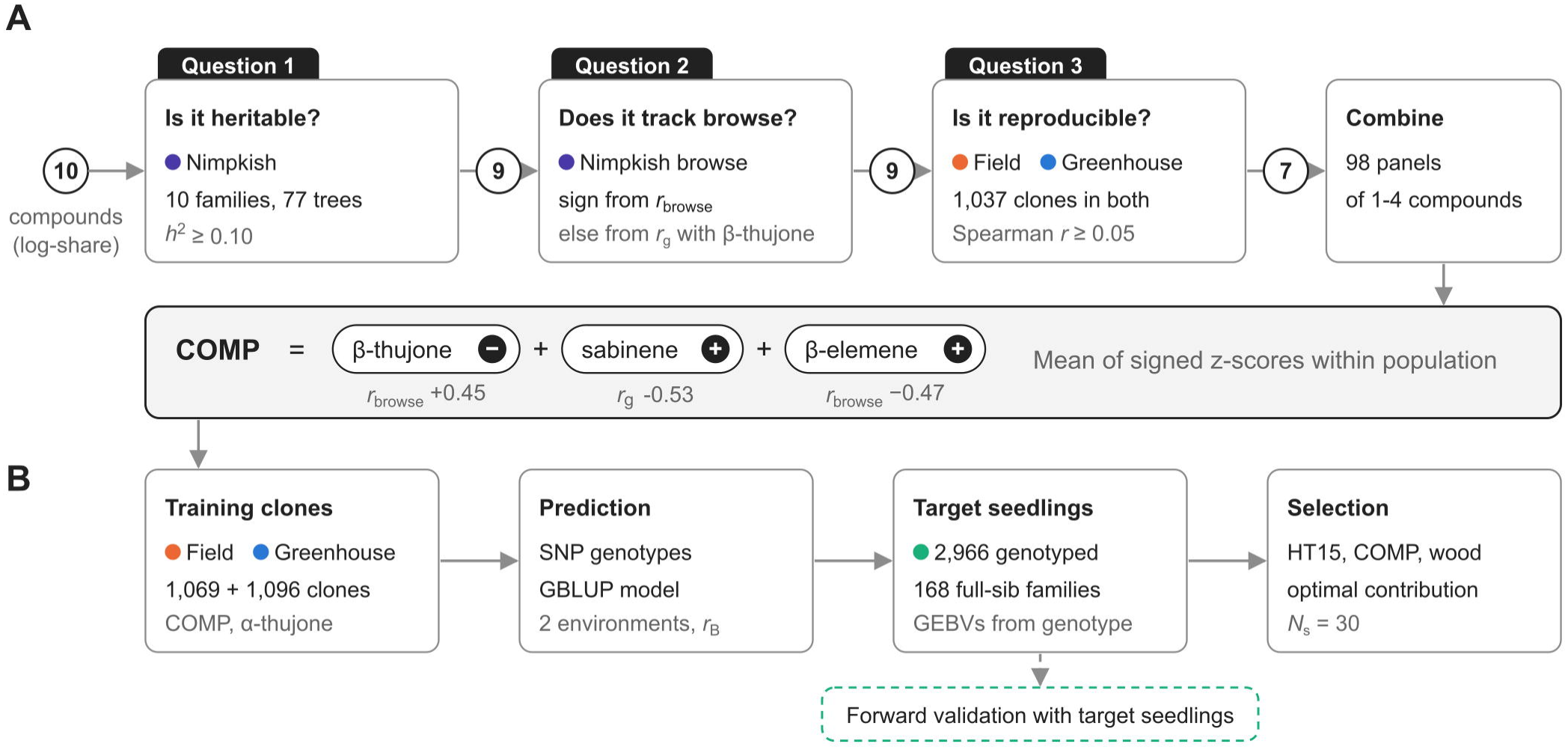
Construction and implementation of the composite foliar terpene trait, COMP. (A) Each of the 10 candidate compounds (the nine monoterpenes matched to authentic standards and β-elemene; Table S3) was tested with the three questions of Section 2.8, in turn. Circles give the number of compounds left after each step. **Question 1:** Is it heritable? Narrow-sense *h*² in the Nimpkish population (pedigree animal model); kept if h² ≥ 0.10. **Question 2:** Does it track browse? The sign of a compound is the opposite of its correlation with the family browse breeding value (*r*_browse_) when |*r*_browse_| ≥ 0.15; otherwise it follows the cross-environment genetic correlation (*r*_g_) with β-thujone when |*r*_g_| ≥ 0.15. A compound with neither correlation was dropped (none of the nine). **Question 3:** Is it reproducible across environments? Spearman *r* between the field and greenhouse values of the clones measured in both; kept if r ≥ 0.05. Combine: all panels of one to four of the seven compounds were scored and the panel β-thujone (−), sabinene (+) and β-elemene (+) was adopted (Section 2.8; Table S6). Under each compound: the correlation determining its sign. COMP is the mean of the sign-weighted z-scores of the three log-shares, standardized within each population. (**B**) COMP was measured on the training clones and fitted in a GBLUP model with SNP-based genomic relationships and one additive effect per environment, linked by the type-B genetic correlation *r*_B_. GEBVs of the target seedlings (mean of the field and greenhouse GEBVs) were used for optimal contribution selection on indices of height at 15y (HT15), COMP, and total wood extractives (TWE; *N*_s_ = 30 relative to the founders). The target GEBVs were checked against previously established monoterpene chemistry: *r* = 0.20 with log(sabinene / β-thujone) (forward validation; Figure 4).

Due to the small number of families (*n* = 10), a browse correlation near zero can change the sign of a compound (e.g. ‘-’ to ‘+’ or vice-versa); thus, we let browse assign a sign only when |*r*_browse_| ≥ 0.15. Below this threshold, sign was instead derived from the compound’s cross-environment genetic correlation with reference compound (i.e., β-thujone, the monoterpene with the greatest |*r*_browse_| that also passes all remaining filters), subject to a similar floor of |*r*_g_| ≥ 0.15 (no browse data was available for the training populations). If neither correlation cleared this floor, the compound was dropped.

Candidate compounds were selected for the panel search if *h*^2^ ≥ 0.10, cross-environment *r* ≥ 0.05, and a sign could be assigned; seven of the ten included compounds passed (Table S5). We excluded any panel with browse correlation exceeding the threshold |*r*_browse_| > √(Rel × 0.746) to account for shared family-level variance, where Rel is the family-mean reliability of the panel score and 0.746 is the mean reliability of browse BVs. We then formed panels of every subset of one to four compounds from the qualifying pool and scored each as a composite (see below) on its own leave-one-family-out *h*^2^ and cross-environment reproducibility, ranked by accuracy = √(*h*^2^_LOFO_ × cross-env *r*). Ranking stability was verified using a family-level bootstrap (2,000 resamples); we also split the 1,037 clones 500 times into random halves, selecting panels on one half and evaluating on the other, and found no selection bias in cross-environment correlation. The highest-ranked panel was composed of β-elemene alone; in order to avoid relying too heavily on a single compound of uncertain identity, we elected to use a panel of β-elemene, sabinene, and β-thujone, to preserve the contrast of the thujone pathway (Table S6).

For each compound *c* and sample *i* in the final selected panel, we standardized log-share within population:

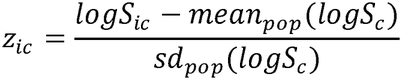

and computed the composite as the sign-weighted mean across the *k* panel compounds:

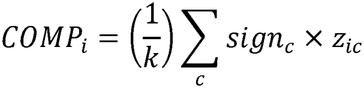

For comparison, we also analyzed α-thujone, β-thujone, sabinene, and β-elemene individually. These are the dominant components of the foliar terpene profile: thujone (α- and β-thujone tested together) was the most repellent western redcedar monoterpene in deer feeding trials, deer prefer western redcedar with low total foliar monoterpenes, α-thujone (the dominant foliar monoterpene, and nearly genetically identical to total foliar monoterpene content [*r*_g_ = 0.97; Gamal El-Dien et al. 2024]) was used as a browse resistance trait in previous GS in western redcedar, and sabinene is the biosynthetic precursor of the thujones (Vourc’h *et al*. 2002a; Kimball *et al*. 2012; Gamal El-Dien *et al*. 2022, 2024; Shalev *et al*. 2023). Meanwhile, β-elemene alone was the top-ranked panel in our panel search. We estimated genetic parameters for all four compounds with model (3). We carried out cross-validation and forward validation on α-thujone as a single-compound benchmark for COMP; however, we did not use single compounds as selection criteria and report α-thujone as a correlated response, and constrained loss of α-thujone to zero in four of the indices used for selection (Section 2.13). In model (3), each compound was analyzed on the IBB-normalized scale; to facilitate the mixed-model analyses, we divided these values by 100,000.

### 2.9 Statistical analysis

For estimation of genetic parameters and prediction of BVs, we fitted a linear mixed-effects model based on genomic best linear unbiased prediction (GBLUP). For comparison, we also fitted one linear kernel (GB) and two non-linear kernel models (Methods S5): Gaussian kernel (GK; Gianola and van Kaam 2008) and arc-cosine kernel (AK; Cuevas et al. 2019), both of which have been shown to improve predictive ability of genomic models in other conifers (Cappa *et al*. 2026).

### 2.10 Linear mixed models

The GBLUP model for all traits was fitted in ASReml-R 4.2 (Butler *et al*. 2017) using the AI-REML algorithm as:

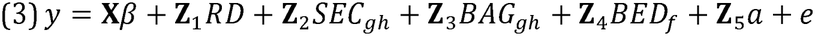

Where *y* is the vector of phenotypes, β is a vector of fixed effects including field and greenhouse population means and column position for field samples modeled as a first-order linear relationship; *RD* is a vector of the random effect of GC-MS run date in format *yyyy-mm-dd*, *SEC_gh_* and *BAG_gh_* are vectors of the random effects of greenhouse section and tissue collection bag, respectively, defined only over greenhouse records; *BED_f_* is a vector of the random effect of planting bed defined only over field records; *a* is a vector of additive genetic effects; and *e* is a vector of residuals. **X** and **Z_1-5_** are design matrices relating observations to fixed effects and random effects, respectively (Table S7).

Model performance was assessed using a likelihood-ratio test following Self and Liang (1987). Because the greenhouse plants are cuttings of the field ramets, we also tested a clone effect common to both environments and not linked to the genomic relationship matrix G (Table S7). The hypothesis *r*_B_ = 1 was tested with a likelihood-ratio test against a model with *r*_B_ fixed at 0.999 (*p* = ½P(χ²O > D); Table 2). Model (3) was used for all traits (COMP, α-thujone, β-thujone, sabinene, and β-elemene) and to predict genomic estimated BVs (GEBVs).

**Table 2.** Heritability (*h*^2^), type-B genetic correlation between greenhouse and field (*r*_B_) and GEBV accuracy of COMP, the three compounds that make up COMP, and α-thujone, from model (3).

| **Trait** | ***h*<sup>2</sup>, greenhouse** | ***h*<sup>2</sup>, field** | ***r*<sub>B</sub>** | ***p* (*r*<sub>B</sub> = 1)** | **GEBV accuracy, greenhouse / field** |
|---|---|---|---|---|---|
| COMP | 0.468 (0.054) | 0.432 (0.051) | 0.813 (0.051) | < 0.001 | 0.81 / 0.81 |
| α-Thujone | 0.148 (0.044) | 0.223 (0.056) | 0.527 (0.146) | < 0.001 | 0.61 / 0.66 |
| β-Thujone | 0.142 (0.043) | 0.284 (0.054) | 0.708 (0.125) | 0.010 | 0.65 / 0.70 |
| Sabinene | 0.177 (0.045) | 0.335 (0.054) | 0.956 (0.095)<sup>*</sup> | 0.500 | 0.74 / 0.75 |
| β-Elemene | 0.356 (0.040) | 0.623 (0.050) | 0.930 (0.036) | 0.001 | 0.84 / 0.86 |

Estimates (SE) from model (3) (ASReml-R; Table S7), fitted to 1,084 greenhouse and 1,059 field records of 1,116 genotyped clones. COMP, mean of the sign-weighted, *z*-scored log-shares of β-thujone (-), sabinene (+) and β-elemene (+); single compounds, IBB-normalized amounts. *h*<sup>2</sup> = σ<sup>2</sup><sub>A</sub> / (σ<sup>2</sup><sub>A</sub> + σ<sup>2</sup><sub>e</sub>). *p* (*r*<sub>B</sub> = 1), likelihood-ratio test against *r*<sub>B</sub> fixed at 0.999 (boundary test). GEBV accuracy, mean over the genotyped clones of √(1 - PEV / (*G*<sub>ii</sub>σ<sup>2</sup><sub>A</sub>)), where PEV is the prediction error variance.
\* Not fully converged.

To assess the relative contributions of additive and non-additive genetic variance, we used the following linear model:

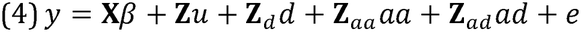

Where *u* is all random effects included in model (3), *d* is a vector of dominance effects, *aa* is a vector of additive × additive epistatic effects, and *ad* is a vector of additive × dominance epistatic effects.

To estimate narrow-sense heritability (*h*^2^) and the type-B genetic correlation *r*_B_ = *cov*_A_(*f*, *gh*)/√σ^2^_A(f)_× σ^2^_A(gh)_ between field and greenhouse, we fitted model (3) to the log-share of each of the 10 compounds in each environment (Figure S2). Broad-sense heritability (*H*^2^) was estimated using model (4). Parameters were estimated using vpredict and the delta method in ASReml-R, and we compared *r*_B_ among compound classes (monoterpene hydrocarbons, oxygenated monoterpenes, sesquiterpene) (Methods S1).

Genomic correlations of COMP and α-thujone with height (HT15), diameter (DBH15) and total wood extractives (TWE; the sum of the heartwood thujaplicins and lignans) were estimated with bivariate models, one for each pair of traits and each environment (greenhouse or field). Foliar terpene data was taken from the field and greenhouse ramets in this study, and growth and TWE were obtained from the original training ortets (Gamal El-Dien *et al*. 2022; Shalev *et al*. 2023). Genomic correlation of TWE with HT15 was estimated on the same ortets, fitting the residual covariance. Because the traits were measured on different plants of the same genotypes, residual covariances were fixed at zero and the genetic covariances were estimated through G over all genotypes.

### 2.11 Cross-validation

We used cross-validation (CV) of our models to assess the predictive ability (PA) as the Pearson’s correlation between the CV prediction and the adjusted phenotype of the test clones in each environment, and two measures of predictive accuracy: PACC = PA/√*h*^2^ (Legarra *et al*. 2008); and PACC_LR_ = √[*cov*(*û*_p_, *û*_w_)/σ^2^_A_], where *û*_p_ and *û*_w_ are the predictions of the test clones from the partial (CV) data and from the whole data with the same model, and σ^2^_A_ is their genetic variance in the whole-data fit, as described by Legarra and Reverter (2018).

All models were fitted to the adjusted phenotypes and compared with one design, CV1 (prediction of new genotypes). Of the 1,027 genotyped clones with records in both environments, 103 (∼10%) were sampled at random as the test set in each of 50 partitions. Both the greenhouse and the field records of the test clones were masked, the models were fitted to the remaining records, and the test clones were predicted in each environment. GBLUP was fitted in ASReml-R with an unstructured genetic (co)variance between the two environments, as in model (3). The same 50 partitions were used for both traits (COMP and α-thujone) and for the kernel models (Methods S5). All metrics were calculated in each partition and environment and averaged over partitions. We assessed the value of the greenhouse records by comparing GEBV accuracy, predictive ability (CV1 and CV2) and field response to selection with records from one or both environments (Table S8).

### 2.12 Independent validation in the target population

GEBVs for COMP and α-thujone were tested against the foliar monoterpenes measured in the target seedlings (Gamal El-Dien *et al*. 2024). Since the previously published seedling terpene analysis used GC-FID and different units, we used log-ratios of two compounds measured in the same sample (log[sabinene/β-thujone]; log[sabinene/α-thujone]; log[β-thujone/α-thujone]), the log-share of each compound in the total monoterpenes and, for α-thujone, the log amount. We report the Pearson’s correlation (95% CI) between GEBV and seedling phenotype for all seedlings, for each relatedness class (both, one or no parent shared with the training population), and within full-sib families (both variables centered on the family mean). Approximate accuracy was *r*/√*h*^2^, where seedling *h*^2^ was estimated in ASReml-R from a genomic model with G, full-sib family and residual effects. The genetic correlation between the clonal (GC-MS) and the seedling (GC-FID) measurement of each log-ratio was estimated with a bivariate REML model on the two sets of plants, which share G. Because no genotype was measured in both sets, the genetic correlation was estimated directly with a correlation structure (corgh in ASReml-R).

### 2.13 Target prediction and selection

The operational objective of the study was to select individuals from a target population of seedlings for foliar terpene traits associated with deer-browse resistance while maintaining genetic gain for growth. We used optimal contribution selection to maximize genetic gain while constraining loss of genetic diversity, targeting GEBVs of all 2,966 target seedlings for 14 selection criteria: a) COMP; b) HT15; c) TWE; d-f) indices of COMP and HT15 with weights 1:1, 1:2, and 2:1; g-j) indices of HT15, COMP, and TWE (HCW) with weights 3:1:1, 2:1:1, 2:1:2, and 2:2:1; and k-n) the same four HCW indices with no loss of α-thujone (see below). Each index is a weighted sum of GEBVs standardized across the 2,966 target trees. α-thujone was not an index trait and we report its expected change as a correlated response (Table S9). In the HCW indices, weights were selected to give height highest priority; more weight on COMP has a slightly higher cost on height gain than more weight on wood.

For optimal selection, we used the diversity target of the 2020 operational selection, a status number (*N*_s_; the number of unrelated, non-inbred trees that would have the same mean coancestry as the entire group) of 30 relative to the founders (the parents of the target trees) (Gamal El-Dien *et al*. 2024). The target trees have a mean pedigree coancestry of 0.010, allowing for an increase in coancestry of Δ*F* = 0.0065 (Methods S6). We constrained the group coancestry of the selected trees to allow the same increase over the mean kinship of all 2,966 target trees as candidates. Each criterion was solved with optiSel v2.1.0 (Wellmann 2019) using G and the above coancestry bound, and was verified against two other methods: GOCSMA (Waldmann 2025, adapted for monoecious species and using G), and OPSEL v2 (Mullin 2017) with pedigree coancestry ≤ 1/(2 × 30) and no limit on the contribution of a tree (Methods S6). For the four restricted HCW indices (k-n), one more constraint kept the contribution-weighted mean α-thujone GEBV of the selected trees at or above the mean of the 2,966 target trees (no loss of α-thujone); these four were solved with optiSel and GOCSMA only (Methods S6).

Genetic gain was calculated as the contribution-weighted mean GEBV of the selected trees minus the mean of the target population, in SD of the target GEBVs. We compared the three selection methods for the nine criteria with HT15 or COMP and no α-thujone restriction (Table S10), and compared each selection with the 119 seedlings deployed to seed orchards in 2020 (Gamal El-Dien *et al*. 2024) (Table S9).

We asked whether selection on COMP could improve browse resistance more than selection on browse itself. The response in browse to selection on COMP, relative to the response to direct selection on browse, is |*r*_g_| × *a*_COMP_/*a*_browse_ (Falconer and Mackay 1996), where |*r*_g_| is the absolute genetic correlation of COMP with browse and *a* is the accuracy of selection on each trait: the square root of *h*^2^ for selection on single-tree phenotypes, or the mean COMP GEBV accuracy of the target seedlings for GS. This assumes the same selection intensity and generation interval for both traits. Selection on COMP therefore gives the larger response only if |*r*_g_| is greater than *a*_browse_/*a*_COMP_, which we call the minimum |*r*_g_|. Because *r*_g_ could not be estimated with a model from ten families, we approximated |*r*_g_| from the family-level correlation of COMP with browse, corrected first for extreme-group sampling (Thorndike Case II, as above) and then for error in the family means, by dividing by √(Rel × 0.746), as for the panel threshold (Spearman 1904). We calculated 50% and 95% confidence intervals with Fisher’s *z* for ten families and corrected their bounds in the same way.

## 3. RESULTS

### 3.1 Deer-browse damage is heritable and differs among families

Through a deer-browse field trial, we scored deer-browse damage across two sites and over two years for 4,516 trees (Table 1). Due to difference in access by deer, there was spatial structure of deer-browse across the two sites (AR1 0.56-0.89), with higher deer-browse on the West site: 56% of trees in 2019 were moderately or heavily browsed in the West site, compared with 42% in the East site (Figure 1). Narrow-sense heritability, *h*^2^, was 0.18 (0.06) and 0.12 (0.04) in the East and West sites, respectively (Figure 3A; Table S1).

**Figure 3.**
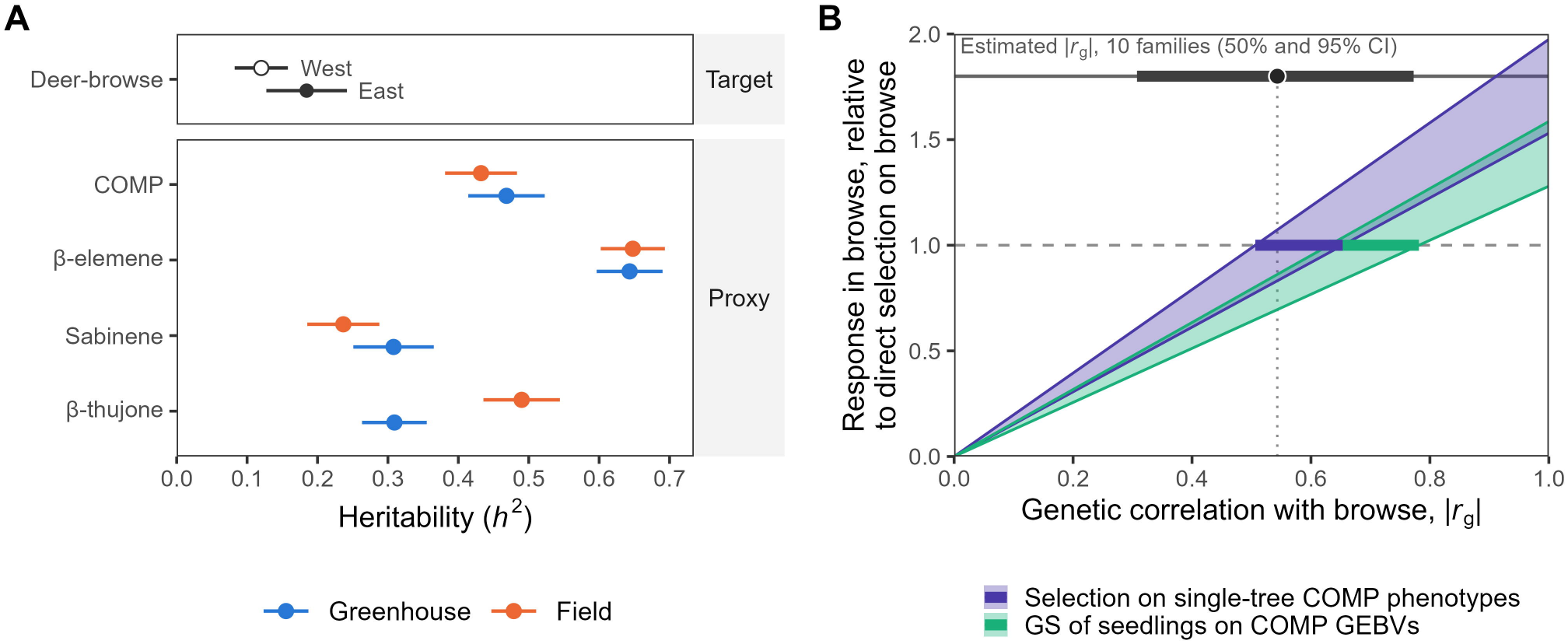
Deer-browse is less heritable than its foliar terpene proxy, and selection for COMP delivers most of the response to direct selection for browse. (A) Narrow-sense heritability (*h*^2^) of deer-browse at each Nimpkish site (Table S1), and of COMP and the log-shares of its three compounds in the greenhouse (blue) and the field (orange) (Table 2; Figure S2). Bars are ± 1 SE. (B) Response in browse to selection for COMP, relative to direct selection for browse, against the genetic correlation of COMP with browse (|*r*_g_|), for the same selection intensity and generation interval (Falconer and Mackay 1996). The two bands are selection on single-tree COMP phenotypes and GS of the 2,966 target seedlings. Above the dashed line, selection for COMP gives a larger response and the thick segments mark the minimum |*r*_g_| (0.51-0.65 for phenotypes, 0.63-0.78 for GS). Top: |*r*_g_| estimated from the ten Nimpkish families (point, 0.54), with 50% (thick bar) and 95% (thin bar) confidence intervals. Dotted line marks |*r*_g_| on the bands.

Over the 32 families in this study, family mean BVs for deer-browse ranged from −0.33 (best-performing) to 0.34 (worst-performing). The type-B genetic correlation of browse between the two sites was 0.76 (SE 0.19), and a model with one additive effect for both sites was not worse (*p* = 0.07; Table S1). When model (1) was fitted to each year or to each site alone, family BVs were weakly correlated (*r* = 0.27 between years and 0.04 between sites); however, the ten selected families still maintained best/worst grouping: in every separate fit, the five least-browsed families had negative BVs and the five most-browsed families had positive BVs, except two near zero at the West site. Two families in the best-performing group (335 and 493) were selfed (one parent tree; *F* = 0.5). A total of 464 trees were included in these ten families; of these, 80 trees were selected (40 best and 40 worst), and foliar tissue from 79 trees was successfully extracted for chemical analysis (Table S2).

### 3.2 A high-throughput GC-MS pipeline for quantifying foliar terpenes

Across the three populations (Nimpkish, field, and greenhouse) we extracted terpene metabolites from 2,286 samples (Nimpkish, 79; field, 1,097; greenhouse, 1,110) over a period of 13 months. We removed 44 outlier samples, leaving 2,242 samples for analysis (Nimpkish, 77; field, 1,069; greenhouse, 1,096).

Accurately measuring and comparing metabolite profiles by GC-MS across large sample numbers is not trivial due to possible variation in GC conditions. Using a Kovats-indexed (KI) approach, we were able to isolate 291, 138, and 146 peaks in the samples from the Nimpkish, field and greenhouse populations, respectively. The dominant peak was α-thujone, representing 40-58% of the retained signal (Table S3). A total of 26 peaks within ±3 KI overlapped between the three populations and had measurements across all samples. Of these, 16 were associated with known mono- and sesquiterpene standards. Of these, 9 monoterpenes matched authentic standards with same molecular ion and share in all three populations (MSI level 1), and one putative sesquiterpene with KI 1384-1389 in the three populations matched the literature KI (Adams 2007) and base ion m/z 93 for β-elemene, together with other minor ions (147, 107, 81), and matched β-elemene in the Wiley NIST library (MSI level 2). Together, these 10 candidates represent 79-92% of the total signal (Table S3).

### 3.3 A composite terpene deer-browse resistance trait based on heritability, browse association, and reproducibility across environments

To build a composite chemistry-based browse resistance trait, we looked for terpene compounds that could broadly satisfy three main criteria to be used in a panel search (Figure 2A; Table S5):

#### Is it heritable?

Narrow-sense heritability *h*^2^ for the ten candidate compounds ranged from 0 (α-pinene) to 0.82 (γ-terpinene) in the Nimpkish population, with SE of 0.20-0.30 (Table S5). When one family was left out in turn, the lowest *h*^2^ ranged from 0 (α-pinene and myrcene) to 0.67 (γ-terpinene). One compound, α-pinene, had an *h*^2^ < 0.10, and was excluded from the panel search.

#### Does it track deer-browse?

A compound was assigned a sign from browse when |*r*_browse_| ≥ 0.15 (correlation of family-mean log-share and family-mean BV), and otherwise from its genetic correlation *r*_g_ with β-thujone; four compounds passed the *r*_browse_ threshold (β-thujone and limonene, oriented negatively; β-elemene and terpinolene, positively) and the other five derived their signs from *r*_g_ (sabinene, γ-terpinene and α-thujene positively; α-thujone and myrcene negatively) (Table S5). However, none of the family-level browse correlations was significant (*p* ≥ 0.056; Table S4); therefore, the sign is used to orient each compound in a composite, but it does not determine whether the compound alone deters browse.

Fitting family BVs of model (1) to each site alone, β-thujone share was positively correlated with browse only at the West site (*r* = 0.59, *p* = 0.074; East *r* = −0.05), whereas β-elemene was negatively correlated at both sites (*r* = −0.39 East and −0.32 West, *p* ≥ 0.26; Table S4).

#### Is it reproducible across environments?

We assessed all compounds for whether their cross-environment Spearman *r* ≥ 0.05. This ranged from −0.02 (α-pinene) to 0.49 (β-elemene) (Table S5). In addition to α-pinene (−0.02), limonene (0.005) and γ-terpinene (0.04) failed to meet this threshold and were excluded from the panel search.

Seven of the ten compounds were chosen for the panel search: α-thujene, sabinene, myrcene, terpinolene, α-thujone, β-thujone, and β-elemene (Table S5). In total, we assessed 98 panels of one to four compounds for all seven candidate terpenes. Seven panels with accuracy < 0.05 exceeded the browse-correlation threshold and were excluded, leaving 91 panels (Table S6). The top panel in 73% of 2,000 family bootstraps and all 500 split half holdouts was β-elemene alone, with an accuracy of 0.51. To avoid relying on a single MSI level 2 compound, we opted to select a panel which included β-elemene, β-thujone, and sabinene for the deer-browse resistance trait, COMP, to preserve the contrast with the established sabinene-thujone pathway (Figure 2A; Table S6). The selected panel COMP ranked 25 out of 91 panels. COMP had an *h*^2^ of 0.23 (0.21) and *h*^2^_LOFO_ was 0.12 in the Nimpkish population. Cross-environment *r* was 0.33, *r*_browse_ was −0.53 (−0.33 after correction for extreme-group sampling), and accuracy was 0.20. The 14 top-ranked panels (excluding β-elemene alone) had higher accuracy (0.24-0.34) but weaker *r*_browse_ (−0.38 to +0.03). COMP was higher in the least browsed families, but not significantly (*r* with family BV = −0.53, permutation *p* = 0.12; Worst - Best *d* = −1.41, *p* = 0.056; Table S4). None of the other tests (single compounds, within families and the ten compounds together) was significant after Benjamini-Hochberg multiple test correction (Table S4).

Total terpene content was not associated with browse (*r* with family BV = 0.12, permutation *p* = 0.73). Within families, COMP score and sabinene share increased with height growth from 2018 to 2019 (*r*_w_ = 0.46 and 0.52, *p* < 0.001). Taller trees were less browsed (*r*_w_ = - 0.33 between height in 2019 and the raw cumulative browse score, *p* = 0.017), and the correlations of COMP and sabinene with cumulative browse score were weak (*r*_w_ = 0.13 and 0.14, *p* = 0.30 and 0.19; Table S4).

### 3.4 A three-compound contrast (COMP) represents a heritable browse-oriented trait in a multi-environment trial of western redcedar

We assessed COMP, α-thujone, β-thujone, sabinene, and β-elemene in a multi-environment trial of 1,116 genotypes from field ramets taken from a previously established GS training population, and greenhouse ramets taken from the field ramets (Gamal El-Dien *et al*. 2022, 2024). Narrow-sense heritability *h*^2^ of COMP was 0.43 (0.05) in the field and 0.47 (0.05) in the greenhouse (model [3]; Figure 3A). The type-B genetic correlation of COMP across environments, *r*_B_, was 0.81 (0.05), significantly lower than 1 (*p* < 0.001; Table 2; Figure S2). The correlation of greenhouse and field GEBVs of COMP was 0.85 (Figure S3). Clone effect variance common to both environments was 0.019 (0.012, *p* = 0.054), and the field position of the donor field ramet did not predict measured greenhouse values (*p* ≥ 0.26; Table S7).

Single-compound *h*^2^ (IBB-normalized amounts) was 0.14-0.36 in the greenhouse and 0.22-0.62 in the field, and *r*_B_ was higher for β-elemene (0.93) and sabinene (0.96) than for COMP, but lower for β-thujone (0.71) and α-thujone (0.53) (Table 2). For the log-shares of the ten candidate compounds, no clear pattern was observed across different compound classes, with *r*_B_ ranging from 0.45 to 1.00 among monoterpene hydrocarbons, measuring at 0.91 for β-thujone but only 0.36 for α-thujone, and 0.88 for β-elemene (Figure S2).

The date that each sample was analyzed on the GC-MS explained 17% of the field and 40% of the greenhouse variance for COMP, and 23-55% for the single compounds (Table S7, Figure S4). Negative *r*_g_ of COMP and of log(sabinene/β-thujone) with α-thujone was consistent across measurement scale and population. Sabinene and β-thujone were negatively correlated on composition but positively on total amount, where both rise with total terpene production (Methods S3).

We also assessed the value of the greenhouse records (Table S8). Selection on greenhouse phenotypes recovered 77-88% of the direct field response in the top 10-20% of clones (expected, 85%), but a genomic model trained on greenhouse records alone gave only 59-66% of the field response of a field-trained model. With records from both environments, the mean accuracy of field clone GEBVs for COMP increased from 0.76 (field records only) to 0.81, and the PA of the field value of a clone measured only in the greenhouse increased from 0.41 to 0.49 (CV2). For new genotypes (CV1), gain was +3% (field) and +6% (greenhouse) for COMP, and about zero for α-thujone.

Given the *h*^2^ of browse (0.12-0.18) and of COMP (0.43-0.47), selection on COMP would improve browse resistance more than direct selection on browse only if the genetic correlation of COMP with browse, |*r*_g_|, is at least 0.51-0.65 for selection on single-tree phenotypes, or 0.63-0.78 for GS of the target seedlings (mean COMP GEBV accuracy 0.55; Figure 3B). After correction for extreme-group sampling and for error in the family means, the family-level correlation of COMP with browse (|*r*| = 0.53) gave an approximate |*r*_g_| of 0.54 (50% CI 0.31-0.77; 95% CI −0.14 to 1), within the minimum range for single-tree selection and below that for GS (Figure 3B). At this value, selection on COMP would give 83-107% of the response to direct selection on browse for single-tree phenotypes, and 69-86% for GS.

### 3.5 Genetic variation of COMP and α-thujone is mostly additive and well predicted by GBLUP

We estimated the non-additive components of genetic variation for COMP and α-thujone using model (4). Dominance and epistatic variance were small and not significant (COMP *p* ≥ 0.17; α-thujone *p* ≥ 0.32). With all non-additive terms in model (4), broad-sense heritability *H*^2^ of COMP was 0.55 (greenhouse) and 0.51 (field), against *h*^2^ of 0.47 and 0.43; for α-thujone it was 0.16 and 0.25, vs. 0.15 and 0.22.

While α-thujone had a lower GBLUP PA than COMP (0.22 vs 0.37 in the greenhouse), as expected from its lower heritability, predictive accuracies were similar (PACC 0.57 vs 0.54; PACC_LR_ 0.52 vs 0.54; Table 3). Linear and non-linear kernel models were not more accurate than GBLUP for either trait (PACC gains −0.011 to +0.003; Methods S5).

**Table 3.** Predictive ability (PA) and prediction accuracy (PACC, PACC_LR_) of GBLUP (model [3], ASReml-R) for COMP and α-thujone in cross-validation of new genotypes (CV1). Means (SE) over 50 partitions.

| **Trait, environment** | **PA<sup>†</sup>** | **PACC<sup>‡</sup>** | **PACC<sub>LR</sub><sup>§</sup>** |
|---|---|---|---|
| COMP, greenhouse | 0.367 (0.028) | 0.536 (0.041) | 0.542 (0.013) |
| COMP, field | 0.406 (0.026) | 0.617 (0.039) | 0.603 (0.011) |
| α-Thujone, greenhouse | 0.221 (0.034) | 0.575 (0.088) | 0.520 (0.013) |
| α-Thujone, field | 0.286 (0.026) | 0.606 (0.056) | 0.578 (0.011) |

In each partition, 103 of the 1,027 genotyped clones with records in both environments were the test set (both records masked). SE = SD × √(1/50 + *n*<sub>test</sub>/*n*<sub>train</sub>) (Nadeau and Bengio 2003).
† Pearson correlation between the CV prediction and the adjusted phenotype of the test clones.
‡ PA / √*h*<sup>2</sup>, with *h*<sup>2</sup> from Table 2.
§ √[cov(*û*<sub>p</sub>, *û*<sub>w</sub>) / σ<sup>2</sup><sub>A</sub>] (Legarra and Reverter 2018), from the partial-data and whole-data predictions of the test clones.
The correlation between the CV and the whole-data predictions of the test clones (GBLUP), which many forest tree studies report as accuracy, was 0.70 (greenhouse) and 0.75 (field) for COMP and 0.84 and 0.83 for α-thujone (Legarra and Reverter 2018).

### 3.6 GEBVs predict seedling chemistry in the target population

Using previous foliar monoterpene data measured in the target seedling population (Gamal El-Dien *et al*. 2024), we validated our GEBV predictions for COMP and α-thujone (Figure 4). This terpene data was collected by GC-FID, which did not identify or quantify β-elemene, thus we could not validate β-elemene or COMP directly. Rather, we used the log-share of each compound and log-ratio of sabinene and β-thujone to capture the thujone pathway contrast from COMP. Target seedling sabinene:β-thujone broadly increased with increasing COMP predicted GEBV, from 2.13 in the bottom 10% of GEBV to 3.08 in the top 10% (Figure 4A). Correlation of COMP GEBV with seedling sabinene:β-thujone was generally stable across parentage (0.19-0.21), with only the seedlings that share no parent with the training population having a correlation not different from zero (0.10 [-0.10 to 0.30]; *p* = 0.32; *n* = 96; Figure 4B). Within families, the COMP GEBV was still correlated with the seedling ratio (*r* = 0.11; Figure 4B), and approximate accuracy was 0.36 (seedling *h*^2^ = 0.30). The α-thujone GEBVs gave a similar result for log α-thujone (*r* = 0.20; approximate accuracy 0.35; seedling *h*^2^ = 0.34). Averaging the greenhouse and field GEBVs gave correlations at least as high as either environment alone (COMP, 0.20 vs. 0.18 and 0.19; α-thujone, 0.20 vs. 0.19 and 0.18). Cross-method *r*_g_ (clonal vs. seedling) was generally high (sabinene:β-thujone, 0.71; sabinene:α-thujone, 0.54; β-thujone:α-thujone, 0.75), all below 1 (*p* ≤ 0.021; Figure 4C).

**Figure 4.**
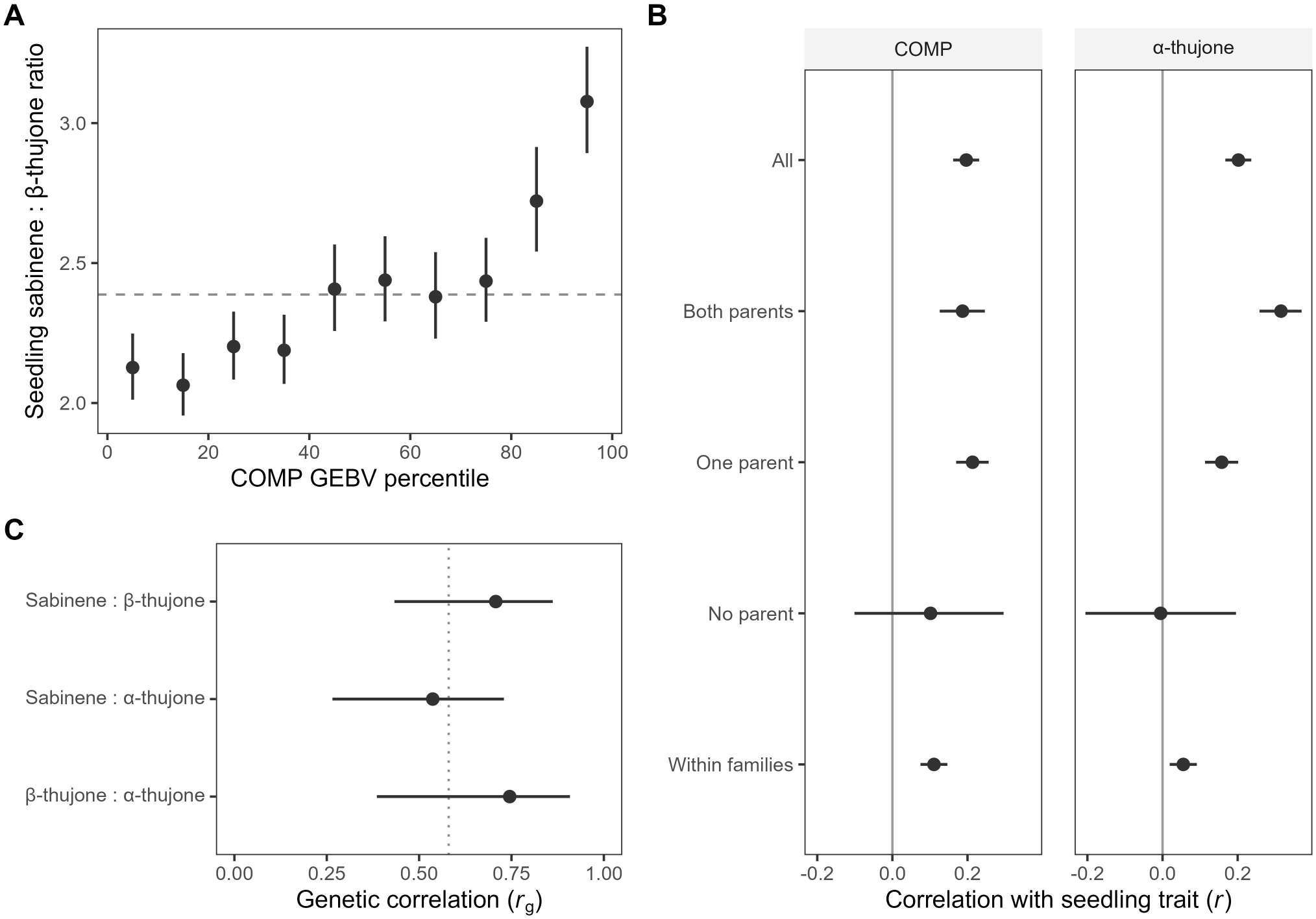
Forward validation of genomic predictions in a target seedling population. GEBVs were predicted from the clonal training population and are the mean of the greenhouse and field GEBVs. Target seedling chemistry was measured earlier by GC-FID (Gamal El-Dien *et al*. 2024). (**A**) Measured sabinene:β-thujone ratio of the seedlings, ranked by COMP GEBV and split into ten groups of 10% (*n* = 295-296 per group). Points are geometric means and vertical bars are 95% confidence intervals. The dashed line is the geometric mean of all seedlings (2.39). (B) Pearson correlation (*r*) between GEBV and matching seedling trait: COMP GEBV with log(sabinene / β-thujone) and α-thujone GEBV with log α-thujone. Correlations are for all seedlings (*n* = 2,955 and 2,963), by the number of parents that the seedling shares with the training population (both parents, *n* = 991-994; one parent, *n* = 1,868-1,873; no parent, *n* = 96), and within families (deviations from the family means; 168 families with ≥ 5 seedlings). (**C**) Genetic correlation (*r*_g_) between the clonal measurement (GC-MS) and the seedling measurement (GC-FID) of three log-ratios, from bivariate REML models (ASReml-R) linked through the genomic relationship matrix (1,116 clonal genotypes; 2,955-2,960 seedlings). The dotted line is the genetic correlation for α-thujone between ortets and seedlings measured with the same method (0.58; Gamal El-Dien *et al*. 2024). Bars in B and C are 95% confidence intervals (Fisher’s *z*).

### 3.7 COMP is independent of height and TWE but antagonistic to α-thujone

While a major goal of this study was to apply COMP as a deer-browse resistance trait in the breeding population, we also wanted to ensure that selection on COMP is not detrimental to height gain, which is the primary objective in the western redcedar breeding program. Mean GEBV accuracy for the 2,966 target trees was 0.55 for COMP, 0.45 for α-thujone, and 0.49 for TWE. Target GEBV *r* was −0.06 for COMP/HT15 and 0.00 for COMP/TWE. However, *r* was −0.45 for COMP/α-thujone, indicating selection on COMP may result in reduced α-thujone levels in the breeding population (Figure S5). COMP was not genetically correlated with HT15 or TWE (|*r*_g_| ≤ 0.13, SE 0.11-0.13; Table S11). COMP GEBVs were also unrelated to total monoterpenes measured in the target seedlings (*r* = 0.01, 95% CI −0.02 to 0.05). HT15 and α-thujone GEBVs were also negatively correlated (*r* = −0.23; Figure S5).

### 3.8 Genetic gain for height and wood chemistry can be maintained under optimal contribution selection on a COMP/height/TWE index

Optimal contribution selection ensures that genetic gain can be maximized while still maintaining sufficient genetic diversity in the breeding population. To optimally select target seedlings for COMP, height, and TWE, we created 14 different possible criteria for selection and examined the impact of selection for each of these on genetic gain for different individual traits. We compared three different optimal selection approaches; unless otherwise stated, results are from optiSel.

Optimal selection on COMP alone resulted in a genetic gain of +2.01 (SD of target GEBVs) for COMP, with gain of +0.04 for HT15 and −0.80 for α-thujone. Comparatively, selection on HT15 alone, reflecting the traditional breeding objective, results in HT15 gain of +1.35 (+29.8 cm), 3.5% of the target mean (Figure 5; Table S9). Indices of COMP and HT15 kept 35-82% of the height gain and 62-95% of the COMP gain (Figure 5B), and selection on TWE alone gave +1.70 SD (+36%). Selection for an HCW index of 3:1:1 maintains 85% of the gain in height compared to selecting on HT15 alone, while also maintaining 45% and 37% of the gain in COMP and TWE, respectively. Reducing the ratio to 2:1:1 reduces the gain in HT15 by ∼11 percentage points, while increasing gain in both COMP and TWE by ∼10 percentage points (Figure 5B). Inclusion of COMP in the selection criteria always reduces the share of β-thujone while increasing the share of sabinene (response of the log-shares: sabinene +0.35 to +1.06 SD, β-thujone −0.32 to −1.08 SD). Under selection on COMP alone, β-elemene, β-thujone, and sabinene comprise 58%, 24%, and 19% of the share of COMP genetic gain, respectively.

**Figure 5.**
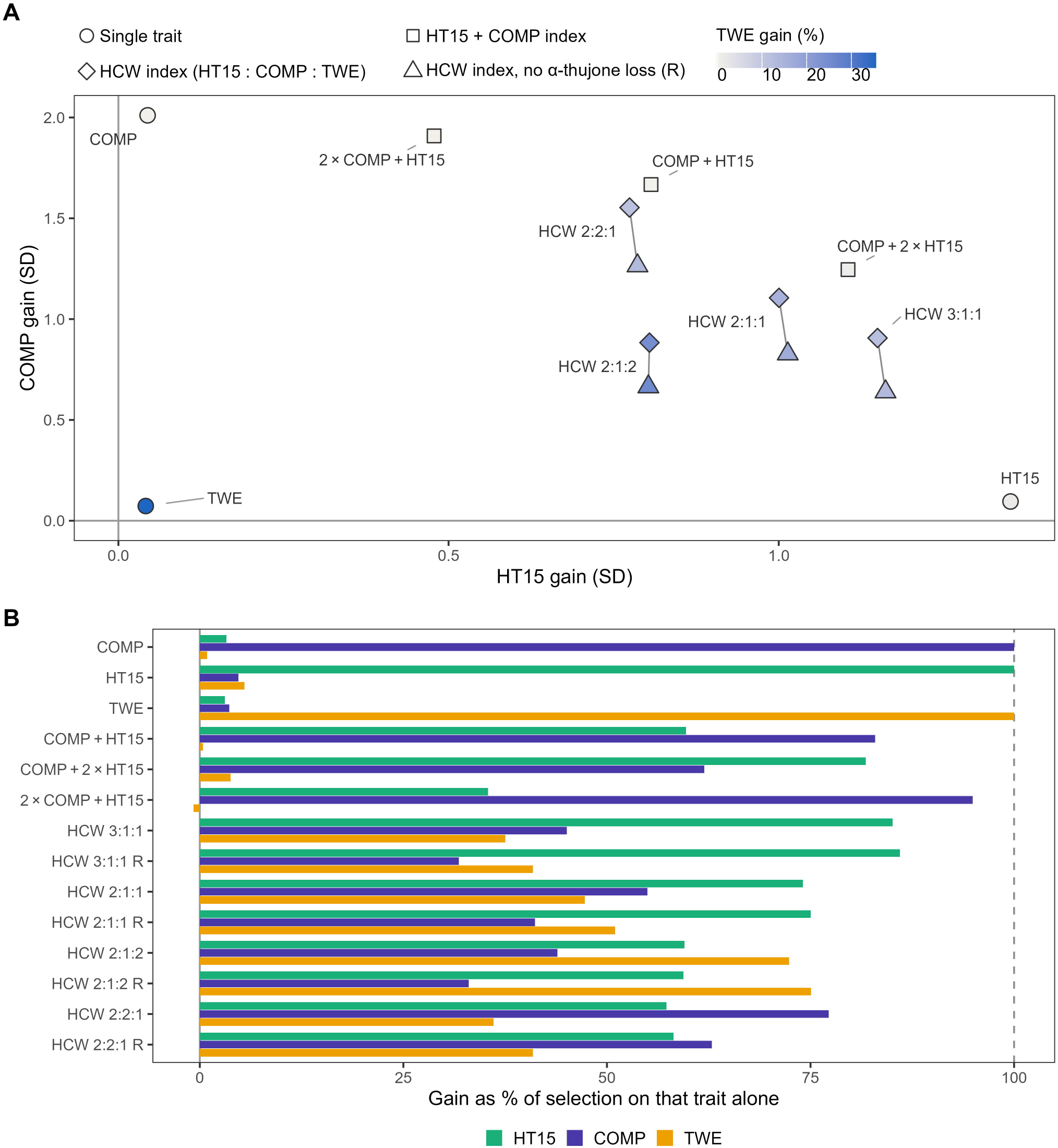
Selection indices with height, COMP and TWE retain most of the height gain and add large gains in COMP and TWE. (**A**) Predicted genetic gain in height at age 15 (HT15) against gain in COMP. Fill shows the gain in total wood extractives (TWE, %). Each point is one selection criterion: a single trait (circles), an index of HT15 and COMP (squares), or an index of HT15, COMP and TWE (HCW, diamonds; the numbers are the weights of HT15:COMP : TWE). Triangles (R) are the same four HCW indices with no loss of α-thujone; i.e., the mean α-thujone GEBV of the selected group was constrained to be no lower than the mean of the target seedlings. A line joins each restricted index to its unrestricted index. Indices are weighted sums of the GEBVs standardized across the target seedlings. (**B**) Gain in each trait as a percentage of the gain from selection on that trait alone. For every criterion, optimal contributions were found with optiSel, with the mean coancestry of the selected group constrained to K + (1 - K)Δ*F*, where K is the mean genomic coancestry of the target seedlings and Δ*F* = 0.0065 is the increase in coancestry that an *N*_s_ of 30 relative to the founders allows (Section 2.13). Gains are the contribution-weighted mean GEBV of the selected seedlings minus the mean of all target seedlings, in standard deviations (SD) of the target GEBVs. The TWE gain is 100 × *exp*(gain) - 1 on the scale of the TWE GEBVs (ln[TWE]).

Because COMP and α-thujone are negatively correlated (*r* = −0.45; Figure S5), each HCW index lowers α-thujone by 0.38-0.71 SD. If we restrict our indices to the same ratios but with no loss of α-thujone, HT15 remains approximately the same (100-102%), while COMP is reduced (71-81%) and TWE is increased (104-113%; Figure 5A). Restricted and unrestricted selections share 62-80% of the contribution.

Both optiSel and GOCSMA use the genomic realized relationship matrix, G, to estimate optimal contributions, and these methods share more than 99.9% of the contribution. OPSEL, which uses pedigree data, shares 56-71% with the other two, and selects 104-144 trees vs optiSel’s 148-205, with genomic *N*_s_ = 32-40, vs. optiSel’s 60.0, and predicts 6-8% more index gain (Figure S6, Table S10). The HCW indices of this study share 19-30% of the contribution with the 119 seedlings selected for height, TWE, and foliar total monoterpenes by Gamal El-Dien et al. (2024). The selected seedlings and their contributions for all 14 criteria are found in Data S1.

At the same genomic diversity (genomic *N*_s_ = 60.0 vs. 57.5), the HCW 2:1:1 index gave 1.7 times the height gain of the 2020 set of 119 seedlings (1.00 vs. 0.59 SD; +22 vs. +13 cm), the same gain in TWE (0.80 SD), and a gain of 1.11 SD in COMP (vs. 0.18 SD); with the α-thujone restriction, gains were 1.01 SD for height, 0.87 SD for TWE, and 0.83 SD for COMP (Table S9). Predicted total foliar monoterpenes changed by −0.4% with selection on COMP alone and by −0.1 to +0.1% with the HCW indices (+1.0 to +1.5% with the restriction), against +21.5% for the 2020 set (using the GEBVs of Gamal El-Dien et al. 2024).

## 4. DISCUSSION

Forest trees experience diverse ecological interactions with native and invasive pests and pathogens at all life stages, and understanding the chemical ecology of tree defense is critical for selecting resistant trees in breeding programs. Selection of trees resistant to deer-browse could reduce the use of physical protection such as plastic cones, mesh, and fencing for seedling plantations, resulting in substantial economic and environmental benefits. However, resistance to an herbivore is a trait of an ecological interaction, not of the tree alone, which makes it difficult to select for directly.

In a previous study, we used GS to predict BVs for western redcedar wood extractives and growth traits, successfully applying early selection for late-expressed traits in western redcedar (Gamal El-Dien *et al*. 2024). Here, we extended this approach to chemical defense against deer-browse, using a foliar terpene trait as a proxy for indirect selection. Deer-browse had low heritability, and family BVs from a single site or year were imprecise, although the genetic correlation of browse between sites was high (0.76). We built a composite foliar terpene trait, COMP, from compounds that were heritable, tracked browse in a field trial, and were reproducible across environments; in contrast to browse, COMP was heritable and stable between field trees and greenhouse cuttings; we showed that COMP can be predicted with genomic models and validated in the next breeding cycle; and we found that COMP can be added to selection for height and TWE at the operational diversity target while keeping most height gain.

These results meet most requirements of a proxy for indirect selection. Selection for COMP would give a larger response in browse than direct selection for browse only if the genetic correlation of COMP with browse, |*r*_g_|, is at least 0.51-0.65 for single-tree selection, or 0.63-0.78 for GS of seedlings (Figure 3B). Approximate |*r*_g_| from ten families (0.54) is within the first range and close to the second, and would give 69-107% of the response to direct selection on browse. A browse progeny trial can be scored one to two years after planting, so it does not noticeably extend a breeding cycle of 25-30 years. The advantage of selection for COMP is that it needs no deer exposure and can be applied to every seedling before planting. The expected response to selection depends on the best estimate of *r*_g_. However, ten families give a wide confidence interval that includes zero, and the estimate may be optimistic, because COMP and the signs of two of its compounds were chosen using browse in the same ten families. COMP is therefore a low-cost proxy that is expected to improve browse resistance, but its value should be confirmed in a browse trial of selected trees. Our results are similar to those for needle acetophenones linked to spruce budworm resistance in white spruce (*h*^2^ 0.43-0.57; GS accuracy 0.63-0.67; null or weak genetic correlations with growth and wood traits; Beaulieu *et al*. 2020). Unlike that study, we chose the proxy from damage scored in a field trial, and unlike studies of *Eucalyptus* and marsupial browsers (O’Reilly-Wapstra *et al*. 2004; Andrew *et al*. 2007), we predicted the proxy with genomic models across a breeding cycle and selected for it together with growth and wood traits.

### 4.1 A composite terpene trait for deer-browse resistance

There is evidence to suggest that terpene concentrations in the foliage of western redcedar may deter deer-browse (Vourc’h *et al*. 2001, 2002a; Kimball *et al*. 2012). Vourc’h et al. (2002a) found that Sitka black-tailed deer and roe deer were less likely to feed on apples laced with an α-/β-thujone solution (two oxygenated monoterpene isomers) than on apples laced with other monoterpenes (sabinene, myrcene, α-pinene, and limonene).

Thujone is the most abundant monoterpene (α- and β-thujone together) in western redcedar foliage, at 32-79% of the total monoterpenes in our clones. Thus, previous efforts in selecting western redcedar for deer-browse resistance have focused on selection for α-thujone and total foliar monoterpenes, taken as a sum (Russell 2008; Gamal El-Dien *et al*. 2024). The thujone solution used by Vourc’h et al. (2002a) was composed of ∼33% α-/67% β-thujone; it is not clear which isomer of thujone is most repellent to deer, and whether there are other terpene classes that may be associated with deer-browse resistance, including sesquiterpenes.

Across the ten families, COMP was higher in the less-browsed families, but not significantly (*r* = −0.53, *p* = 0.12). The stock selected for planting in this study was taken from trees selected for monoterpene content (Vourc’h *et al*. 2002b; Russell 2008); this initial selection may result in a narrower range of genetic material on which to enact further selection. Within families, however, trees with a higher COMP score or sabinene share tended to be more browsed than their siblings, the opposite of the between-family direction (Table S4). These correlations are larger than expected from genetics alone. They appear to come in part from the adjustment of browse for tree height in 2019 in model (1): within families, trees that grew more from 2018 to 2019 had a higher COMP score and sabinene share, taller trees were less browsed, and correlations with the cumulative browse score were weak (Table S4). Foliage was sampled in March 2020, several years after browse had been scored; therefore, correlations may also reflect effects of browse on the foliage (Burney and Jacobs 2012). Alternatively, trees may have been browsed for reasons other than their chemistry, for example because their planting position in the trial made them easier for deer to reach.

### 4.2 Why select a composite trait for deer-browse?

In our panel search (a panel is a set of one to four compounds combined into one trait), β-elemene alone was the top-ranked panel, and it ranked first in 73% of our bootstrap resamples (Table S6). We did not use β-elemene alone because 1) it was identified at MSI level 2, and germacrene A can be rearranged into β-elemene at the temperature of the GC-MS injector (250°C; de Kraker et al. 1998); and 2) β-elemene was not identified or quantified in the earlier GC-FID assay of our target seedlings, so it could not be used alone in forward validation. Thus, we elected to select a panel that includes β-elemene, while using the log-share contrast to measure allocation along the putative sabinene/thujone pathway (Foster *et al*. 2013; Gesell *et al*. 2015).

We chose COMP, the 25^th^ highest ranked panel of 91, over panels with higher accuracy because its association with browse was stronger (Table S6). Panels containing α-thujone tended to have a weaker *r*_browse_, in line with the near-zero family correlation of α-thujone with browse, whereas families with a larger share of β-thujone tended to be more browsed (Table S5), which set the negative sign of β-thujone in COMP. Selection on COMP raises the share of sabinene but does not affect its overall amount, consistent with reduced conversion of sabinene to thujone rather than a change in total terpene production. More generally, contrasts between the precursors and products of a known biosynthetic pathway may give heritable, composition-based defense traits in other tree species. As the panel search used only ten families with imprecise estimates, we used these families only to select candidate compounds; the genetic parameters used for prediction and selection came from the clones (Table 2). We used log-shares to avoid biases from tissue mass and response factors, but earlier browse studies give only amounts (Vourc’h *et al*. 2001, 2002a, 2002b; Kimball *et al*. 2012), so our results cannot be compared directly.

### 4.3 Terpene traits are consistent across environments and can be screened early

In contrast to previous studies, we sampled foliar terpenes from both 9-year-old field-planted trees and from 1-year-old rooted cuttings of these field trees grown in a greenhouse.

Measuring the same clones grown in both the greenhouse and field did have clear benefits. Genetic parameters and thus BV rankings for the greenhouse population were very similar to the field (Table 2), while reducing the residual variance by nearly half (Table S7) and allowing for selection on substantially younger clones. Selection on greenhouse phenotypes recovered about the expected share of the direct field response (expectation is *r*_B_×*h*_gh_/*h*_f_ = 0.85; Falconer and Mackay 1996), but a genomic model trained on greenhouse records alone gave a smaller field response than a field-trained model (Table S8).

The greenhouse environment also acted as a replicate of each clone, which increased the accuracy of the field clone GEBVs and the prediction of clones measured only in the greenhouse (CV2; Burgueño et al. 2012), but much less the prediction of new genotypes (CV1; Table S8). Averaging GEBVs across environments resulted in target seedling predictions that were at least as accurate as using either environment alone. Thus, use of 1-year-old rooted cuttings in a greenhouse is an effective and fast approach for training GS models or adding selection records for foliar terpenes, provided GC-MS run order and collection order are sufficiently randomized (in our study, GC-MS run date explained 40% of COMP variance in the greenhouse).

### 4.4 Accurate prediction of terpene traits in a multi-environment trial

Non-linear kernels did not improve upon linear methods for either COMP or α-thujone (Table S12, Figure S7), in contrast with observations by Cappa et al. (2026), who found that AK yielded moderate improvement for monoterpene traits in white spruce [*Picea glauca* (Moench) Voss] (2.3-10.7%). Non-additive dominance and epistatic variance were not significant for either α-thujone or COMP, which is congruent with our previous study (Gamal El-Dien *et al*. 2022). Thus, the genetic variation of these foliar terpene traits in western redcedar appears to be mostly additive, and GBLUP is sufficient for their prediction.

We report PA together with two measures of accuracy, PACC and PACC_LR_, as described by Legarra et al. (2008) and Legarra and Reverter (2018). Each has limitations: PA is bounded by √*h*^2^ and thus cannot be compared between traits or studies differing in heritability, PACC carries error of the *h*^2^ estimate (Ould Estaghvirou *et al*. 2013), and PACC_LR_ needs neither phenotypes nor *h*^2^ (Legarra and Reverter 2018), but it is model-based and detects bias reliably only when the model is close to the true model (Macedo *et al*. 2020).

Many forest tree studies correlate CV predictions with BVs estimated from all data and report it as accuracy (e.g., Gamal El-Dien et al. 2018: 0.68-0.70; Cappa et al. 2026: 0.28-0.76). This correlation estimates the ratio between the accuracies of the partial and whole-data predictions, so it is higher than PACC (Legarra and Reverter 2018; Bermann *et al*. 2021). Using this approach, our prediction accuracy would be 0.70-0.75 for COMP and 0.83-0.84 for α-thujone (Table 3), and COMP accuracy was also higher than for the monoterpenes of white spruce (0.30-0.57 with the linear kernel) (Cappa *et al*. 2026). Where PA was calculated against adjusted phenotypes, as here, foliar terpenes in *Eucalyptus polybractea* ranged from 0.37 (total oil) to 0.71 (1,8-cineole) with GBLUP (Kainer *et al*. 2018), so the PA of COMP (0.37-0.41) is comparable to that of the aggregate terpene traits. Our α-thujone PACC (0.57-0.61) also matched the independent-validation accuracy for α-thujone in the same breeding population (0.53-0.60; Gamal El-Dien et al. 2024). The CV design also affects the estimates: keeping one environment record of each test clone (CV2; Burgueño et al. 2012) increased PA in our data (Table S8), and random partitions of a related population give higher accuracies than prediction across families (Gamal El-Dien et al. 2018: 0.00-0.27 with family folds).

The sabinene/β-thujone contrast, which carries 42% of the COMP gain, was also predicted in our target seedlings (Gamal El-Dien *et al*. 2024). With one parent shared (i.e., half-sibs), correlation of GEBV with seedling trait was equivalent to using all trees or trees sharing both parents, indicating that even reduced relatedness can allow for accurate forward selection, consistent with the results of Gamal El-Dien et al. (2024). More recently, Isik et al. (2026) showed that prediction across generations could be implemented in loblolly pine (*Pinus taeda* L.), provided relatedness between training and validation population remained high and training population size was large (3,000-9,000). Because genetic diversity is low and linkage disequilibrium is extensive in western redcedar (Shalev *et al*. 2022), implementation of GS in future generations may not be as sensitive to these constraints; this will depend largely on the heritability of the trait under selection. For α-thujone, which had a lower *h*^2^, reducing relatedness had a more substantial impact on prediction (Figure 4B; Gamal El-Dien et al. 2024).

### 4.5 Maintaining consistent genetic gain while selecting for chemical and growth traits

While this study largely focused on foliar terpene traits as a mechanism for deer-browse resistance, trees in breeding programs are selected for multiple traits, and for most forest tree species the primary selection objective has remained growth (White 1987; White *et al*. 2007; Burdon *et al*. 2011; Ruotsalainen 2014). Here, we sought to balance selection for genetic gain for growth, while also maintaining ecologically important chemistry traits for both wood fungal rot and foliar deer-browse resistance, with sufficient genetic diversity to sustain a breeding population.

Previously, we established two indices for selection, 1:1:1 and 1:1:2, of height, total foliar monoterpenes, and TWE (Gamal El-Dien *et al*. 2024). The pedigree-based method OPSEL restricted each selection to *N*_s_ = 30, and the two selections were combined into a set of 119 seedlings for propagation, which improved total foliar monoterpenes by 21.5% and TWE by 9.4%, but height by only 2.7%. Here, we replaced total foliar monoterpenes with COMP, added indices that prevent the loss of α-thujone, and used a genomic method for optimal selection, optiSel, with the same diversity target.

Genomic relationships offer three advantages over pedigree relationships for optimal selection in western redcedar. First, they capture relatedness not available in the pedigree: the pedigree assumes that the parents of the target trees are unrelated, non-inbred founders, but G showed inbreeding and close relationships among them (Table S10), consistent with the low diversity and selfing tolerance of western redcedar (Shalev *et al*. 2022). In the polycross training population, pedigree analysis overestimated genetic gain by up to 51% and diversity by up to 44% (Gamal El-Dien *et al*. 2022). Second, G captures Mendelian sampling within full-sib families, where the pedigree can assign only average relationships (Wellmann 2019). Third, using the same G for prediction and for the diversity constraint controls for inbreeding at the genomic level (Sonesson *et al*. 2012). For these reasons, OPSEL predicted slightly more index gain than optiSel at the same diversity target, but its selections had much lower genomic diversity.

Because we used the diversity target of the previous study, our selections had about the same genomic diversity as the 119 seedlings, and we evaluated both sets with the GEBVs of this study. At about equal diversity, the HCW indices gave more height gain than the 2020 set (1.7 times with HCW 2:1:1), a similar gain in TWE, and a much larger gain in COMP, but did not increase total foliar monoterpenes (Table S9). The two sets of indices therefore serve different objectives: the 2020 indices increase total monoterpene content, whereas the HCW indices increase height and shift monoterpene composition toward COMP at the same genetic diversity. The optimally selected sets from this study and the previous study’s set share 19-30% of their contribution, thus providing some alternative families for selection and deployment.

Selection for COMP lowers the β-thujone share and, through the shared thujone pathway, α-thujone. This contrasts with feeding-choice and field trials in which thujones were the most repellent western redcedar monoterpenes (Vourc’h *et al*. 2002a; Burney and Jacobs 2011) and with the preference of deer for western redcedar low in total monoterpenes (Vourc’h *et al*. 2002b; Kimball *et al*. 2012). However, these studies compared a thujone extract or total monoterpene content against controls; none separated α- from β-thujone or varied composition at a constant total, and within our breeding material the β-thujone share, not α-thujone or total terpene content, was associated with more browse (Table S4). COMP also has almost no effect on total monoterpene content (Table S9). Because the browse evidence for COMP is based on ten families, we recommend the restricted indices, which avoid the α-thujone loss at the cost of 19-29% of the COMP gain and none of the height gain (Figure 5A), until COMP is tested directly, for example in a browse trial of seedlings selected for high and low COMP at similar total monoterpene content. Importantly, we found no genetic trade-off between height and COMP in terms of cost of resistance (Herms and Mattson 1992), indicating that selection on both is possible.

### 4.6 Limitations and future directions

There are some limitations to the approach described here. The selection of panels for COMP was based on 77 trees from 10 families, with weak agreement of the family browse rankings between years and sites (for example, β-thujone share was correlated with browse only at the West site), and lower precision of *h*^2^ in the Nimpkish population. Future steps would involve a browse test on families in the GS training population and expanding browse scoring to more families, which is currently under way; these data will allow us to estimate the genetic correlation of COMP with browse precisely. We also observed confounding of GC-MS run date with measured terpenes, likely due to shared order of tissue sample collection and GC-MS sample run, which may be avoided by randomizing future GC-MS runs with respect to tissue collection order (Leek *et al*. 2010; Dunn *et al*. 2011). Technical replication in the GC-MS analysis was not feasible for the large number of samples, but clonal (i.e., biological) replication across environments partly made up for it. Finally, further assessment of β-elemene, which was negatively correlated with browse at both sites, will be useful in investigating the putative importance of this compound to deer-browse resistance.

## 5. CONCLUSIONS

We show that a foliar terpene composition trait associated with deer-browse meets most requirements of a proxy for indirect genomic selection for deer-browse resistance in western redcedar: it is heritable, stable across environments, and can be reliably integrated into a GS pipeline for growth, wood rot resistance and deer-browse resistance. This trait, COMP, was heritable in both field and greenhouse clones, had high prediction accuracy, and was validated in independently measured seedlings from the next breeding cycle. Because COMP is genetically independent of height and wood extractives, optimal contribution selection increases COMP while retaining most of the gain in height and wood extractives. Selection on COMP lowers α-thujone; until a browse trial confirms the effect of COMP on deer and a genetic correlation with browse that is high enough for indirect selection, the restricted indices developed in this study keep α-thujone at the population mean and retain most of the gain for height and wood extractives. Greenhouse-grown cuttings are a fast and reliable way to select new training and breeding material. Currently, the restricted HCW indices can be deployed for operational breeding within BC’s western redcedar breeding program. If browse trials of the selected seedlings confirm lower browse, wider deployment of these selections could reduce the need for physical browse protection in western redcedar plantations, while informing management approaches for deer-browse in other forest trees. More generally, stable, heritable metabolites may serve as genomic proxies for complex biotic resistance traits that are difficult to select for directly.

## DATA AVAILABILITY

Raw data and metadata used to generate tables and figures, novel code utilized to generate results, and derived data products have been deposited at https://github.com/tshalev/deer-browse-resistance and on Zenodo: 10.5281/zenodo.25393244.

## CREDIT AUTHORSHIP CONTRIBUTION STATEMENT

Tal J. Shalev: Conceptualization, Methodology, Investigation, Software, Formal analysis, Data curation, Visualization, Writing - original draft, Writing - review & editing. Justin G. A. Whitehill: Methodology, Investigation, Formal analysis, Writing - review & editing. Michael L. A. E. Easson: Methodology, Investigation, Formal analysis, Writing - review & editing. Chenyong Lang: Investigation, Writing - review & editing. Lise van der Merwe: Resources, Writing - review & editing. Carol Ritland: Methodology, Investigation, Resources, Project administration, Funding acquisition, Writing - review & editing. Alvin D. Yanchuk: Methodology, Resources, Funding acquisition, Writing - review & editing. Omnia Gamal El-Dien: Methodology, Investigation, Formal analysis, Writing - review & editing. Joerg Bohlmann: Conceptualization, Supervision, Project administration, Funding acquisition, Writing - original draft, Writing - review & editing.

## DECLARATION OF COMPETING INTEREST

The authors declare that they have no known competing financial interests or personal relationships that could have appeared to influence the work reported in this paper.

## FUNDING

This work was supported by Genome Canada and Genome British Columbia [CEDaR GAPP 184CED and CEDaRB2 GEN020, to JB and ADY]; the Natural Sciences and Engineering Research Council of Canada [Discovery Grant to JB]; and the Province of British Columbia Land-Based Investment Strategy Tree Improvement program to the western redcedar breeding program. Funding bodies had no role in study design, data collection, analysis, writing, or decision to submit.

## DECLARATION OF GENERATIVE AI AND AI-ASSISTED TECHNOLOGIES IN THE MANUSCRIPT PREPARATION PROCESS

During the preparation of this work the authors used Claude (Anthropic) to organize and check code. After using this tool, the authors reviewed and edited the content as needed and take full responsibility for the content of the published article.

## ACKNOWLEDGMENTS

We thank Rose Schmidt for field work, foliar measurements, sampling and growing support (BC Ministry of Forests); Leandro Neves and Jesse Breinholt for SNP genotyping (Rapid Genomics); and Harley Gordon and Eerik Piirtola for assistance with GC-MS analyses (UBC).

## Notes

https://zenodo.org/records/25393244

### Competing Interest Statement

The authors have declared no competing interest.

