## Supplementary Material for "Indirect genomic selection for deer-browse resistance in western redcedar using a heritable, stable foliar terpene composition trait"

**Methods**

**Methods S1. Description of models used in the manuscript.**

The models are numbered as in the main text.

(1) $y=\mathbf{X}\tau+\mathbf{Z}_{1}r+\mathbf{Z}_{2}a+\mathbf{Z}_{3}\eta+e$

Replicate is assumed to follow a normal distribution $r\sim N(0,\mathbf{I}\sigma_{r}^{2})$ where $\mathbf{I}$ is an $n\times n$ identity matrix and $\sigma_{r}^{2}$ is the variance of replicate within site (replicate codes are unique to a site, so replicates are nested in sites). Additive genetic effects are assumed to follow a normal distribution $a\sim N(0, \mathbf{A}\sigma_{A}^{2})$ where $\mathbf{A}$ is the numerator relationship matrix from pedigree and $\sigma_{A}^{2}$ is the additive genetic variance. $\eta$ is assumed to follow a normal distribution $\eta\sim N\left( \mathbf{0},\bigoplus_{k=1}^{K} \mathbf{I}_{n_{k}}\sigma_{\eta k}^{2} \right)$ where $\oplus$ denotes the direct sum, so that Var($\eta$) is block-diagonal with one block per site; the block for site $k$ is $\mathbf{I}_{n_{k}}\sigma_{\eta k}^{2}$, with $n_{k}$ the number of trees at site $k$ and $\sigma_{\eta k}^{2}$ is the site-specific nugget variance. Residuals are assumed to follow a first-order autoregressive structure $e\sim N\left( \mathbf{0},\bigoplus_{k=1}^{K} \mathbf{R}_{k} \right)$ where $\oplus$ again gives block per site. $\mathbf{R}_{k}=\sigma_{\varepsilon k}^{2}[\sum_{col,k} \otimes\sum_{row,k} ]$; within a site the residual covariance is separable, $\otimes$ denoting the Kronecker product of a first-order autoregressive correlation matrix across columns with one across rows, $[\sum{(\rho)]}_{ij}=\rho^{|i-j|}$. Each site has its own residual variance $\sigma_{k}^{2}$ and its own pair of autocorrelation parameters, so the correlation between two trees $u$ columns and $v$ rows apart is $\rho_{col,k}^{u}\rho_{row,k}^{v}$.

*Reliability of family browse value.* For the browse-correlation threshold of the panel search, the browse value of a family is its mid-parent BV (MP) from model (1) and for a selfed family, it is the BV of its one parent. The reliability of MP is $\mathrm{Rel}=[(\sigma_{A}^{2}-\mathrm{PEV}_{f})+(\sigma_{A}^{2}-\mathrm{PEV}_{m})-2\mathrm{PEC}_{fm}]/(2\sigma_{A}^{2})$, where PEV is the prediction error variance of a parent BV and $\mathrm{PEC}_{fm}$ is the prediction error covariance of the two parents. For a selfed family, $\mathrm{Rel}$ is the $\mathrm{accuracy}^{2}$ of its parent, $1-\mathrm{PEV}/\sigma_{A}^{2}$. PEC was calculated from the mixed-model equations of model (1) without the spatial terms and is expressed as a prediction error correlation (-0.35 to -0.58) and applied to the PEVs of model (1). For family 502, whose parents have no other offspring, this gives $\mathrm{Rel}=2\times\mathrm{accuracy}^{2}=0.635$. Over the ten families, $\mathrm{Rel}$ was 0.746 on average (0.618-0.892; Table S2).

(2) $y_{ij}=\mu+S_{j}+\beta F+a+e$

The inbreeding coefficient $F$ is 0 for outcrossed trees and 0.5 for selfed trees and has a regression coefficient $\beta$ that takes up inbreeding depression from the mean. The additive genetic effects are assumed to follow a normal distribution $a\sim N(0, \mathbf{A}\sigma_{A}^{2})$, where $\sigma_{A}^{2}$ is the additive genetic variance and $\mathbf{A}$ is the numerator relationship matrix from the pedigree, which is block-diagonal by family. Residuals are assumed to follow a normal distribution $e\sim N(0, \mathbf{I}\sigma_{e}^{2})$, with one residual variance for both sites, where $\mathbf{I}$ is an $n\times n$ identity matrix.

(3) $y=\mathbf{X}\beta+\mathbf{Z}_{1}RD+{\mathbf{Z}_{2}SEC}_{gh}+\mathbf{Z}_{3}{BAG}_{gh}+\mathbf{Z}_{4}{BED}_{f}+\mathbf{Z}_{5}a+e$

Run date, greenhouse section, greenhouse collection bag and field planting bed are assumed to follow normal distributions $N(0,\mathbf{I}\sigma^{2})$ where $\mathbf{I}$ is an $n\times n$ identity matrix and $\sigma^{2}$ is the variance of each effect, reflecting uncorrelated variation among discrete blocking units, with each term restricted to its respective population via population-specific design matrices. Run date has its own variance in each population. Population and field column (a linear covariate) are fixed effects. Additive genetic effects are assumed to follow a multivariate normal distribution $a\sim N(0, \mathbf{G}_{0}\otimes\mathbf{G})$, where $\mathbf{G}_{0}$ is a 2×2 unstructured matrix of genetic covariance between populations and $\mathbf{G}$ is an $n\times n$ genomic relationship matrix built from SNP dosages using the VanRaden method (VanRaden 2008) implemented in the Gmatrix function of the AGHmatrix package in R (Amadeu *et al.* 2023). Residuals are assumed to follow a normal distribution $e\sim N(0,\mathbf{R})$ where $\mathbf{R}$ is a block-diagonal variance structure by population with homogeneous variance within each block.

(4) $y=\mathbf{X}\beta+\mathbf{Z}u+\mathbf{Z}_{d}d+\mathbf{Z}_{aa}aa+\mathbf{Z}_{ad}ad+e$

Dominance effects are assumed to follow a normal distribution $d\sim N(0, \mathbf{D}_{0}\otimes\mathbf{D})$, where $\mathbf{D}_{0}$ is a 2×2 diagonal matrix with one dominance variance per population (no covariance between populations) and $\mathbf{D}$ is an $n\times n$ dominance relationship matrix calculated using the Gmatrix function following the method of Vitezica et al. (2013). Epistatic effects are assumed to follow a normal distribution $aa\sim N(0, \mathbf{AA}_{0}\otimes[\mathbf{G}*\mathbf{G}])$ and $ad\sim N(0, \mathbf{AD}_{0}\otimes[\mathbf{G}*\mathbf{D}])$, where $\mathbf{AA}_{0}$ and $\mathbf{AD}_{0}$ are 2×2 diagonal matrices with one epistatic variance per population and $\mathbf{G}*\mathbf{G}$ and $\mathbf{G}*\mathbf{D}$ are the Hadamard products of additive and dominance genomic relationship matrices (Muñoz *et al.* 2014).

**Methods S2. SNP filtering methods.**

We filtered SNPs for a minimum quality score of 30, minor allele frequency of 0.01, depth (minimum depth of 3, minimum mean depth of 15, maximum mean depth of 90), missing data (individuals with more than 40% and SNPs with more than 20% missing data were removed), and allele balance. SNPs with an allele balance greater than 0.2 and less than 0.8, or close to zero were retained. Beagle v5.5 (Browning *et al.* 2018, 2021) was used to impute missing data using the following parameters: burnin=50; iterations=100; imp-states=1600; err=0.00005; window=1500; ne=100; imp-nsteps=50; cluster=0.05; imp-segment=100.

**Methods S3. Scale and closure robustness.**

A log-share is a share of a total, so a correlation between two log-shares can be forced by the shared denominator (closure). We therefore re-estimated the genetic correlations of three trait pairs (sabinene with β-thujone; log[sabinene/β-thujone] with α-thujone; COMP with α-thujone) on six scales: the amount (peak area relative to the internal standard), the log amount, the log-share, the centered log-ratio (CLR) over the 10 candidate compounds, and two additive log-ratios (ALR) to a compound outside the sabinene-thujone pathway (α-pinene or limonene). For the second and third pairs, the scale applies to α-thujone only. In each environment, we fitted bivariate GBLUP models with the design terms of model (3). We also estimated a cross-environment genetic correlation from the covariances between the greenhouse and the field records of the 1,037 clones measured in both environments, with SE from 200 bootstrap resamples of clones; because the two records come from different plants, this estimate has no shared residual and does not use $\mathbf{G}$. Finally, we fitted the first two pairs to an independent data set, the foliar monoterpene concentrations of the original progeny-trial trees (ortets; *n* = 1,499), measured by GC-FID in µg/g dry foliar weight (Gamal El-Dien *et al.* 2022), with site as a fixed effect and replicate and set as random effects; for the ortets, the CLR was over five compounds and myrcene was the first ALR reference.

For log(sabinene/β-thujone) and for COMP, the genetic correlation with α-thujone was negative on every scale and in every data set: -0.39 to -0.81 on the log-share and CLR scales, and -0.29 to -0.66 on the amount and log-amount scales in the clones (-0.04 and -0.05 in the ortets). Sabinene and β-thujone were negatively correlated on the CLR scale in every data set (-0.26 to -0.48) and on the log-share and ALR 2 scales in the clones (-0.24 to -0.55; -0.04 and -0.07 in the ortets), but positively on the amount and log-amount scales (0.25 to 0.62), as expected if both increase with total terpene production. On the ALR 1 scale, this correlation was negative in the greenhouse and across environments (-0.51 and -0.55) and near zero in the field and the ortets (0.01 and 0.13). All estimates are in the data repository.

**Methods S4. Tests of the browse association in the Nimpkish population.**

The browse association of COMP, of total terpene content (log of the total retained signal) and of each candidate compound was tested at two levels (Table S4). Between families (*n* = 10), we correlated the site-adjusted family means of the log-share with the family means of the trees' browse BVs (model [1]), with *p* from 100,000 permutations of the families, and compared the five Worst with the five Best families (difference of the family means in units of their pooled SD; exact *p* over all 252 ways to split the ten families 5/5). We also correlated, for each site, the family means of the trees of that site with the family BVs of model (1) fitted to that site alone (*p* from 100,000 permutations). Within families (77 trees), we computed the partial correlation between the log-share of a tree and its own browse BV, with family and site as fixed effects and *p* from 20,000 permutations within family × site. Because model (1) adjusts browse for tree height in 2019, we also computed the within-family partial correlation with the cumulative browse score without adjustment (Br.cum) and with height growth from 2018 to 2019. Only half of the additive variance segregates within a full-sib family and the $h^{2}$ of browse is low, so we also computed the within-family correlation expected if the additive genetic correlation with browse were 1, $\sqrt{h_{w,trait}^{2}\times h_{w,browse}^{2}}$, where $h_{w}^{2}=½\sigma_{A}^{2}/\text{within-family variance}$. At each level (and for each site), *p* values were adjusted over the traits with the Benjamini-Hochberg method. Finally, we tested the 10 candidate compounds together with PERMANOVA on Aitchison distances (vegan; Dixon 2003) and with sparse partial least-squares discriminant analysis with leave-one-family-out cross-validation (mixOmics; Rohart et al. 2017), with permutation over families for the Best and Worst groups, and within families for the 2019 browse status of the trees.

**Methods S5. Linear and non-linear kernel models (GB, GK and AK).**

We compared GBLUP (model [3]) with a linear kernel regression model with the same genomic relationship matrix, as described by Cuevas et al. (2016) (GB), and with two non-linear kernels, GK and AK. All three kernel models were fitted as two-environment models (a main genomic kernel and an environment-specific kernel) with the BGGE package in R (Granato *et al.* 2018), using a modified custom script adapted from Cuevas et al. (2019). An adjusted phenotype was estimated from the residual of model (3) fitted without the genetic term, plus the trait mean. BGGE was run on the adjusted phenotype divided by its SD, with 14,000 MCMC iterations, a burn-in of 2,000 and a thinning interval of 2.

Following the method of de los Campos et al. (2010) and approach of Momen et al. (2022) and Cappa et al. (2026), we controlled for uncertainty in optimal bandwidth selection by fitting six kernels with bandwidths *h* = 0.1, 0.25, 0.5, 1, 1.5 and 2, and generating a composite kernel weighted by variance component. We implemented AK from 1 to 30 layers as described in Cuevas et al. (2019), and used the number of layers with the highest marginal likelihood. The GK kernel weights and the number of AK layers were estimated again in each CV partition, from the training records only. The kernel models were fitted to the same 50 CV1 partitions as GBLUP (main text, Section 2.11), and differences from GBLUP were tested on the paired partitions with a corrected resampled t-test (Nadeau and Bengio 2003). PACC_LR_ was compared only among the BGGE models, because ASReml and BGGE estimate the additive variance differently.

The GK is defined as:

$$GK_{ij}=exp(-h\parallel w_{i}-w_{j}\parallel^{2})$$

Where $\parallel w_{i}-w_{j}\parallel^{2}=\sum_{k=1}^{m} (w_{ik}-w_{jk})^{2}$ is the squared Euclidean distance between SNP genotype vectors in 0,1,2 format of trees *i* and *j*, and $h$ is the bandwidth parameter controlling rate of decay with genetic distance.

AK can theoretically improve upon other approaches to predictive modeling for genomic data by defining the genetic similarity between individuals *i* and *j* to be the angle *θ* between the vectors of each individual’s SNP genotypes (Cho and Saul 2009). AK can be applied with layers AK*^n^* where the kernel in each new layer *n* is a function of the previous kernel. In this way, AK emulates the performance of a neural network with *n* hidden layers (Cho and Saul 2009; Cuevas *et al.* 2019).

Kernel PA and PACC were not significantly greater than GBLUP for any trait, with PACC gains ranging from -0.011 to +0.003 and PA gains from -1.9% to +0.6% (Table S12; Figure S7). AK settled on one layer in every partition. Within BGGE, PACC_LR_ was lower for GK (by 0.04) and AK (by 0.02-0.03) than for GB (all *p* < 0.001; Table S12).

**Methods S6. Optimal contribution selection**

Optimal contributions were found with three methods. optiSel v2.1.0 (Wellmann 2019) in R and GOCSMA (Waldmann 2025), which we adapted to a monoecious species (one group of candidates whose contributions sum to 1; Julia with JuMP and the COSMO solver), solve the same problem: maximize $c'u$ subject to $c\geq0$, $\mathbf{1}'c=1$ and $c'\mathbf{K}c\leq\overline{K}+(1-\overline{K})\Delta F=0.0083$, where $c$ is the vector of contributions, $u$ is the vector of index values (or GEBVs) of the candidates, $\mathbf{K}$ is half the genomic relationship matrix of the 2,966 target trees, $\overline{K}$ is the mean of $\mathbf{K}$, and $\Delta F=0.0065$ is the increase in coancestry that a status number (*N*_s_) of 30 allows. With *f* = 0.0102, the mean pedigree coancestry of the target trees, ΔF = (1/60 - *f*)/(1 - *f*). All target trees were candidates, with no upper limit on the contribution of a single tree; trees with a contribution above 0.001 were counted as selected (Table S9). In optiSel, we set the offspring number N of candes() to 1,000,000. For the four restricted HCW indices, one more linear constraint, $c'a\geq0$, where $a$ is the vector of α-thujone GEBVs standardized across the 2,966 target trees, kept the mean α-thujone GEBV of the selected group at or above the target mean (no loss of α-thujone); these four were solved with optiSel and GOCSMA. OPSEL (Mullin 2017) constrains the pedigree coancestry of the selected group to $\leq1/{(2\times30)}$, relative to the founders of the pedigree, with no limit on the contribution of a tree. Both bounds allow the same increase in coancestry, but because the pedigree assumes parents are unrelated and gives only average relationships within families, OPSEL groups had a genomic *N*_s_ of only 32-40 (Table S10).

**Figures**

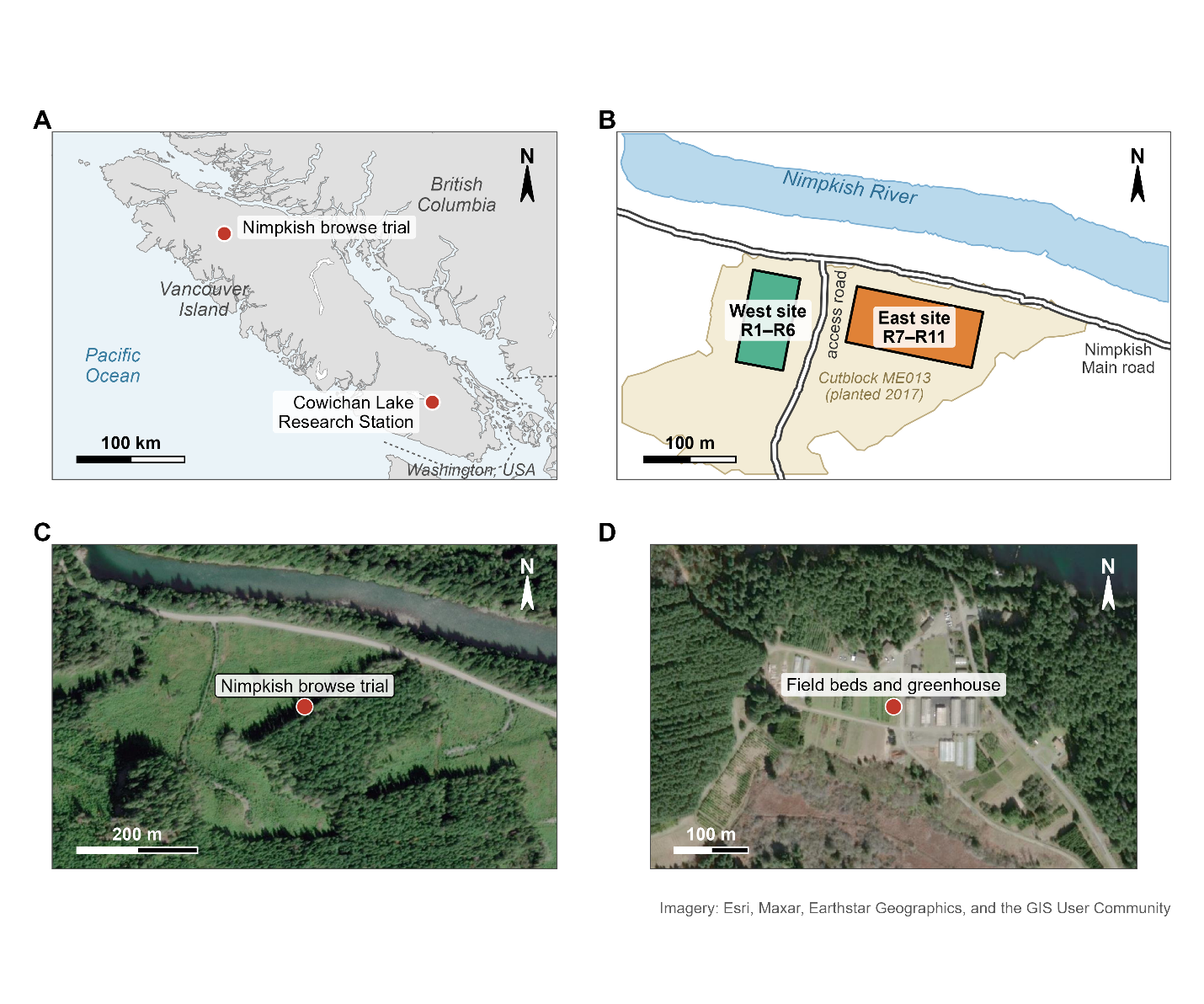

**Figure S1. Maps of trials and populations.** **(A)** Map of Vancouver Island, British Columbia, highlighting the location of the Nimpkish browse trial and the Cowichan Lake Research Station (CLRS). **(B)** Schematic map of the Nimpkish browse trial, highlighting the West (Reps 1-6) and East (Reps 7-11) sites separated by a forest access road. Each replicate had one column of each of the four test stock types (1+ and 2+ rooted cuttings and seedlings) and four or five columns of an unpedigreed control seedlot, in single-tree plots: 5,198 planting positions, with 2,479 test trees of 54 families (11 selfs; 65 parents) and 2,538 control trees. **(C)** Satellite image of the Nimpkish browse trial. **(D)** Satellite image of the field beds (field population) and greenhouses (greenhouse population) at CLRS. Imagery: Esri, Maxar, Earthstar Geographics, and the GIS User Community. Map lines delineate study areas and do not necessarily depict accepted national boundaries.

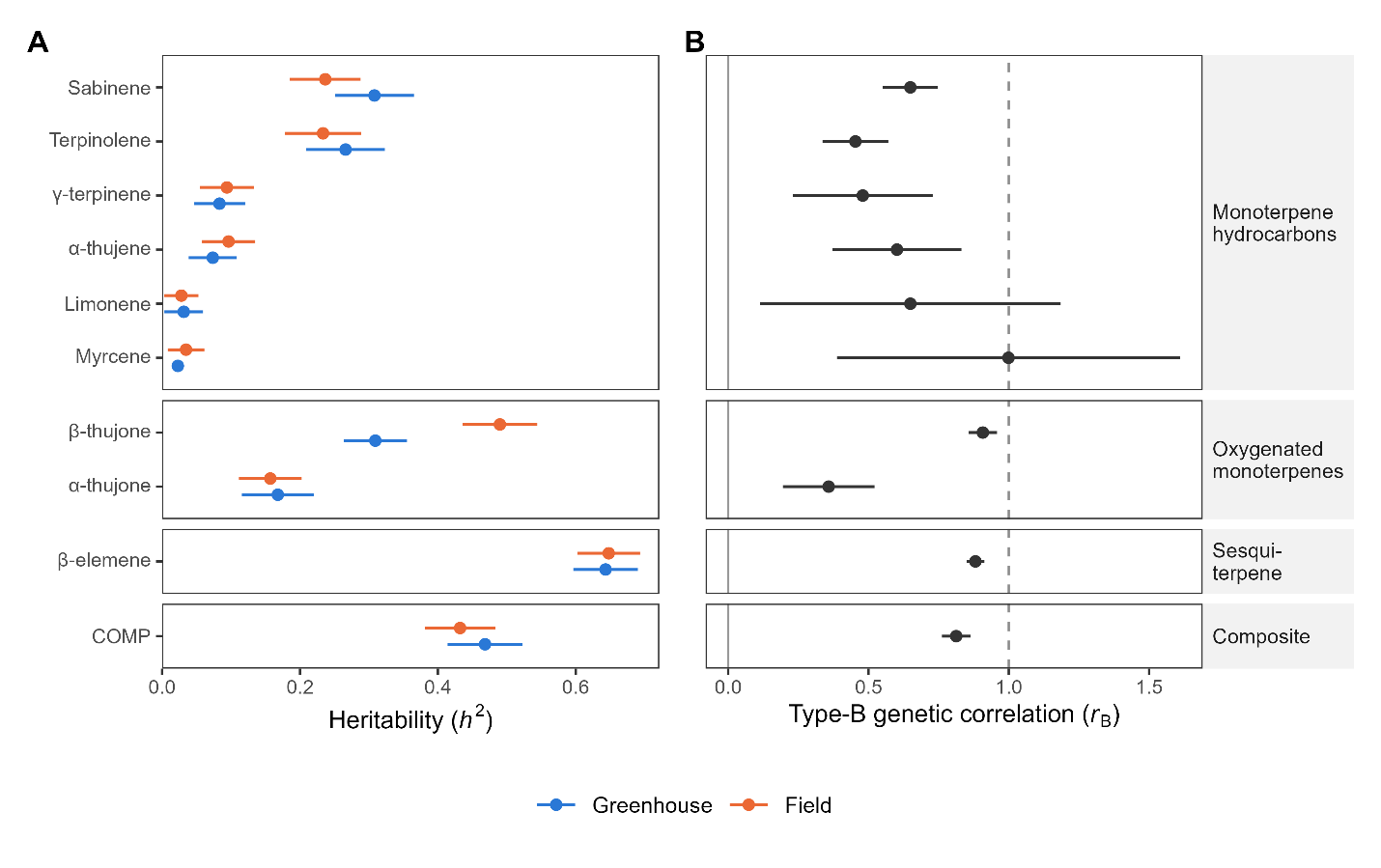

**Figure S2. Heritability and type-B genetic correlation of the log-share of each compound and of COMP.** Narrow-sense heritability (*h*^2^) in the greenhouse (blue) and the field (orange) **(A)** and type-B genetic correlation between the two environments (*r*_B_) **(B)** of the log-share of each compound and of COMP, from model (3). Compounds are grouped by class and ordered by mean *h*^2^ within a class. Points are estimates and bars ± 1 SE. In B, the solid line marks *r*_B_ = 0 and the dashed line *r*_B_ = 1. α-Pinene is not shown because its model did not converge.

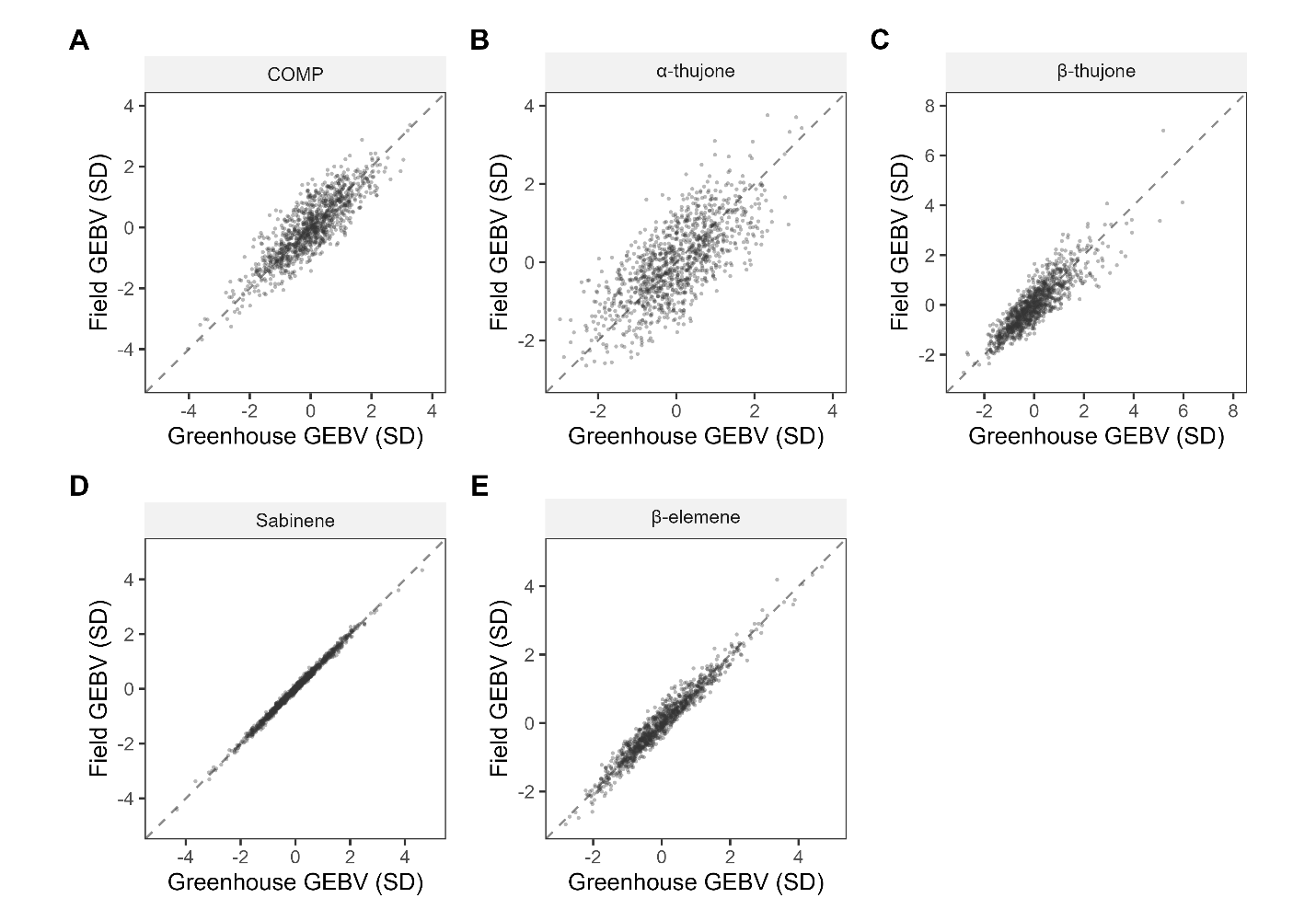

**Figure S3. Greenhouse and field GEBVs of the training clones.** Field against greenhouse GEBVs of the 1,116 genotyped training clones from model (3) for COMP **(A)**, α-thujone **(B)**, β-thujone **(C)**, sabinene **(D)** and β-elemene **(E)**. GEBVs are standardized within each environment (mean 0, SD 1). The dashed line marks equal standardized GEBVs. Pearson correlations between the greenhouse and field GEBVs: COMP *r* = 0.85, α-thujone 0.72, β-thujone 0.88, sabinene 1.00, β-elemene 0.97.

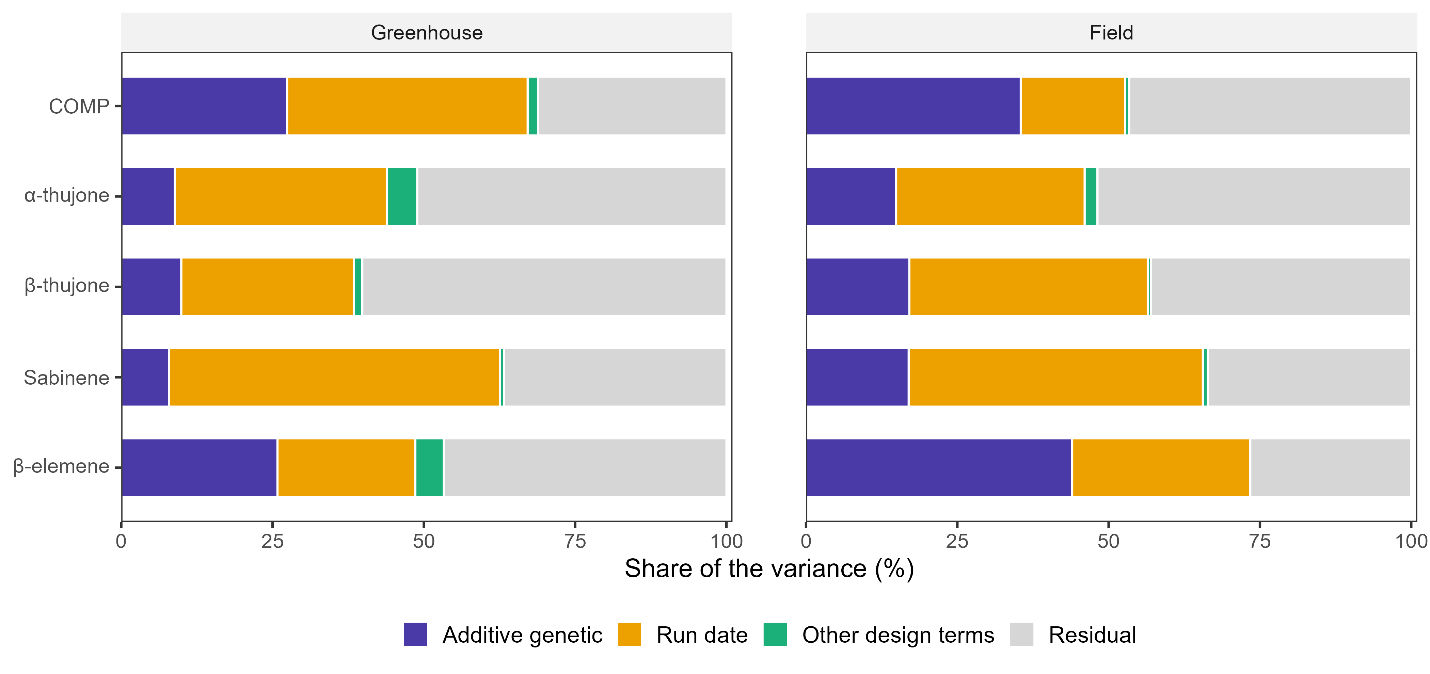

**Figure S4. Run date explained a large share of the variance of every trait.** Share of the variance of COMP, α-thujone, β-thujone, sabinene and β-elemene in the greenhouse and the field due to the additive genetic effect, the GC-MS run date, the other design terms (greenhouse section and collection bag; field bed) and the residual, from model (3). The shares sum to 100% in each environment. COMP is the log-share contrast; single compounds are IBB-normalized amounts.

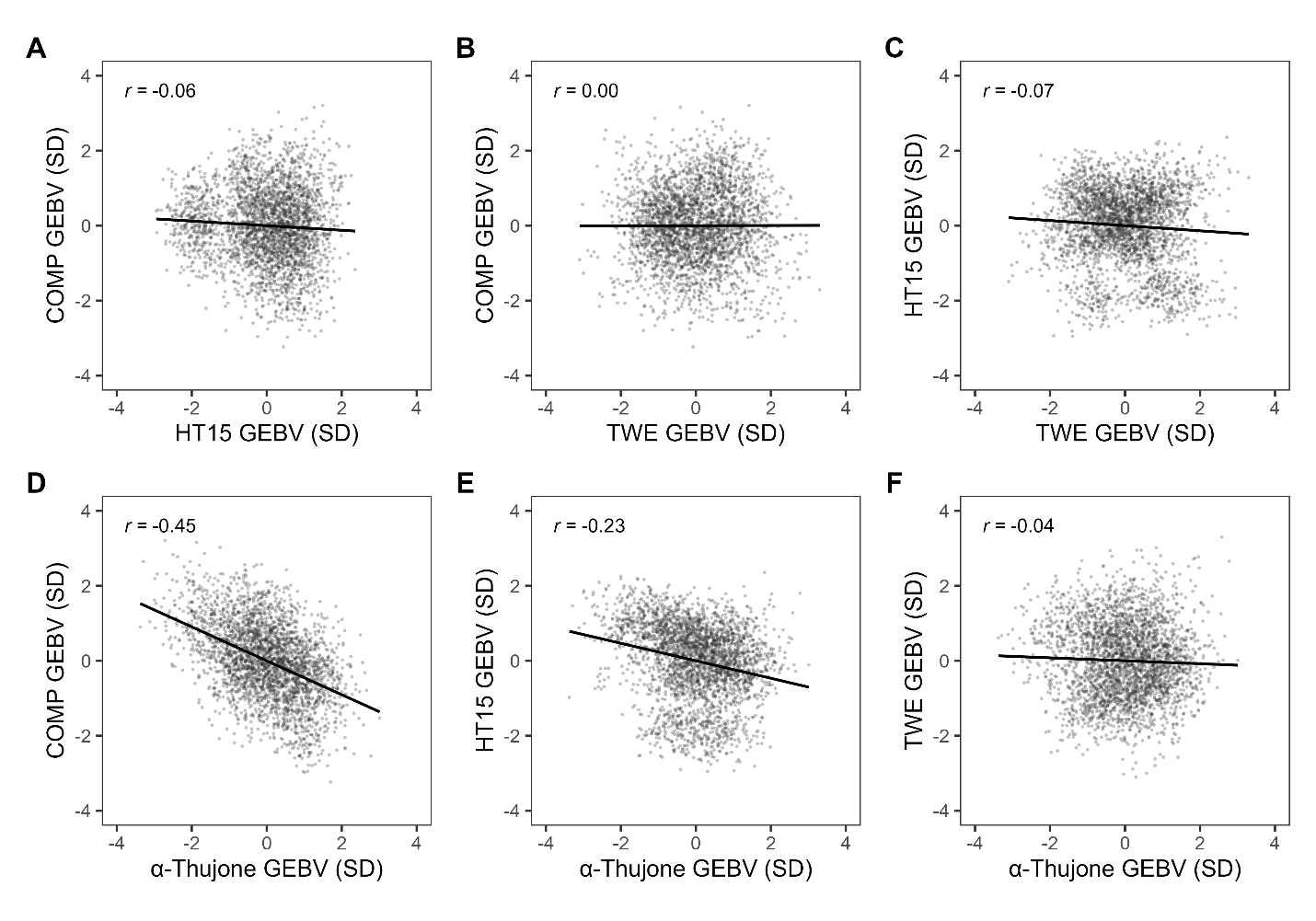

**Figure S5. In the target population, COMP, height and TWE GEBVs are almost independent; COMP and α-thujone GEBVs are negatively correlated.** GEBVs of the 2,966 target seedlings for each pair of COMP, height at age 15 (HT15), total wood extractives (TWE) and α-thujone **(A-F)**. GEBVs are standardized across the target seedlings. COMP and α-thujone GEBVs are the means of the greenhouse and field GEBVs from model (3); HT15 GEBVs are from a GBLUP of the original progeny trial (Shalev *et al.* 2023); TWE GEBVs are from GBLUP of the ortets (main text, Section 2.10). Lines are least-squares fits; *r* is the Pearson correlation.

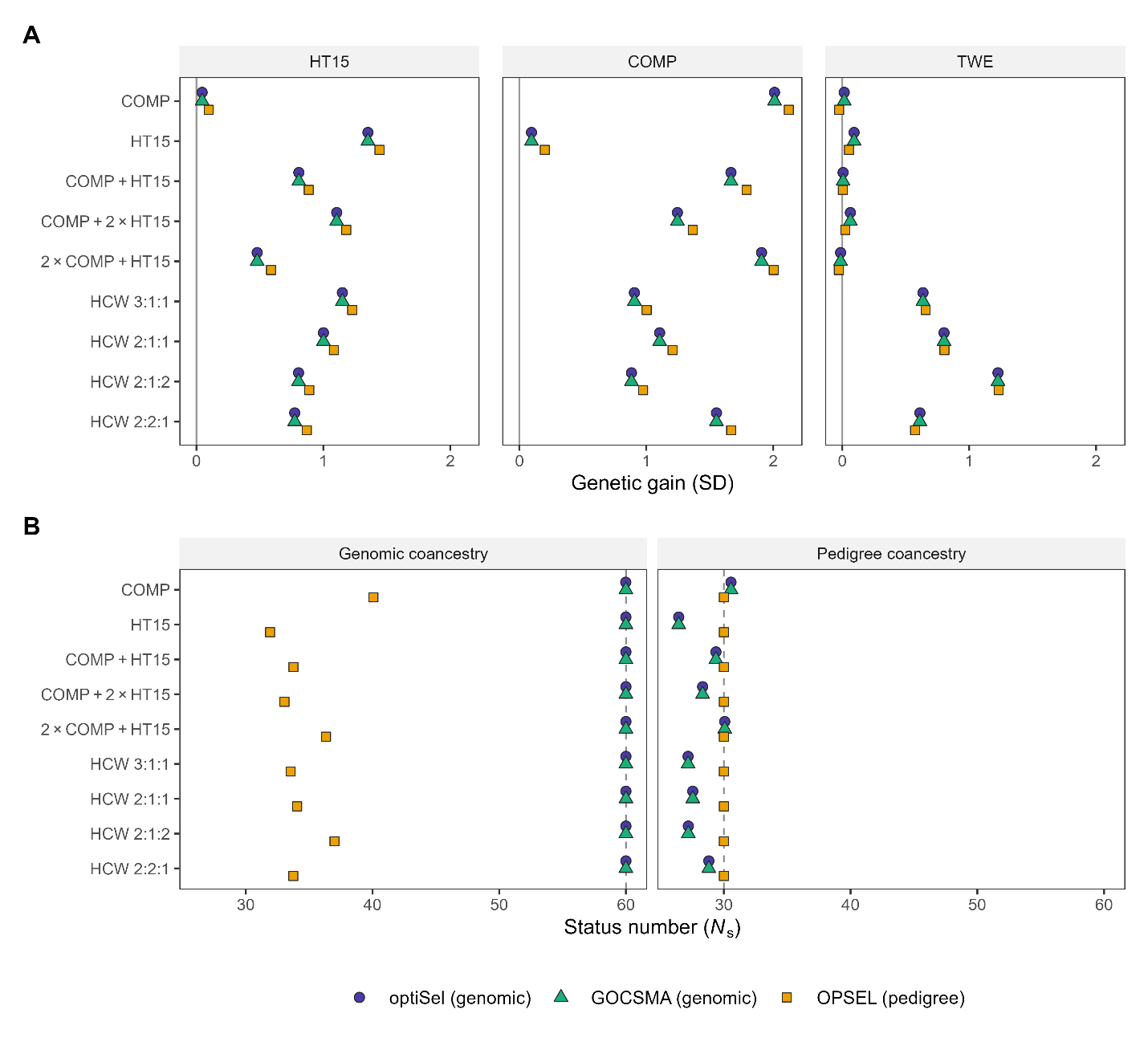

**Figure S6. Agreement of genomic approaches to optimal contribution selection targets.** Optimal contribution selection in the target population (2,966 seedlings) with optiSel (circles) and GOCSMA (triangles), both bounding genomic coancestry (*K* = *G*/2), and with OPSEL (squares), bounding pedigree coancestry at 1/60; all three bounds allow the increase in coancestry of a status number (*N*_s_) of 30 relative to the founders (Methods S6). OPSEL gives slightly higher predicted gains, but its selected groups have a lower genomic *N*_s_. **(A)** Genetic gain in HT15, COMP and total wood extractives (TWE): contribution-weighted mean GEBV of the selected seedlings minus the mean of all target seedlings, in SD of the target GEBVs. **(B)** Status number of the selected group, *N*_s_ = 1/(2**c**′**Xc**), where **c** is the vector of contributions and **X** is the genomic or the pedigree coancestry matrix. Dashed lines mark the status number at each bound. The trees selected and the status numbers are in Table S10, and the gains of optiSel in Table S9.

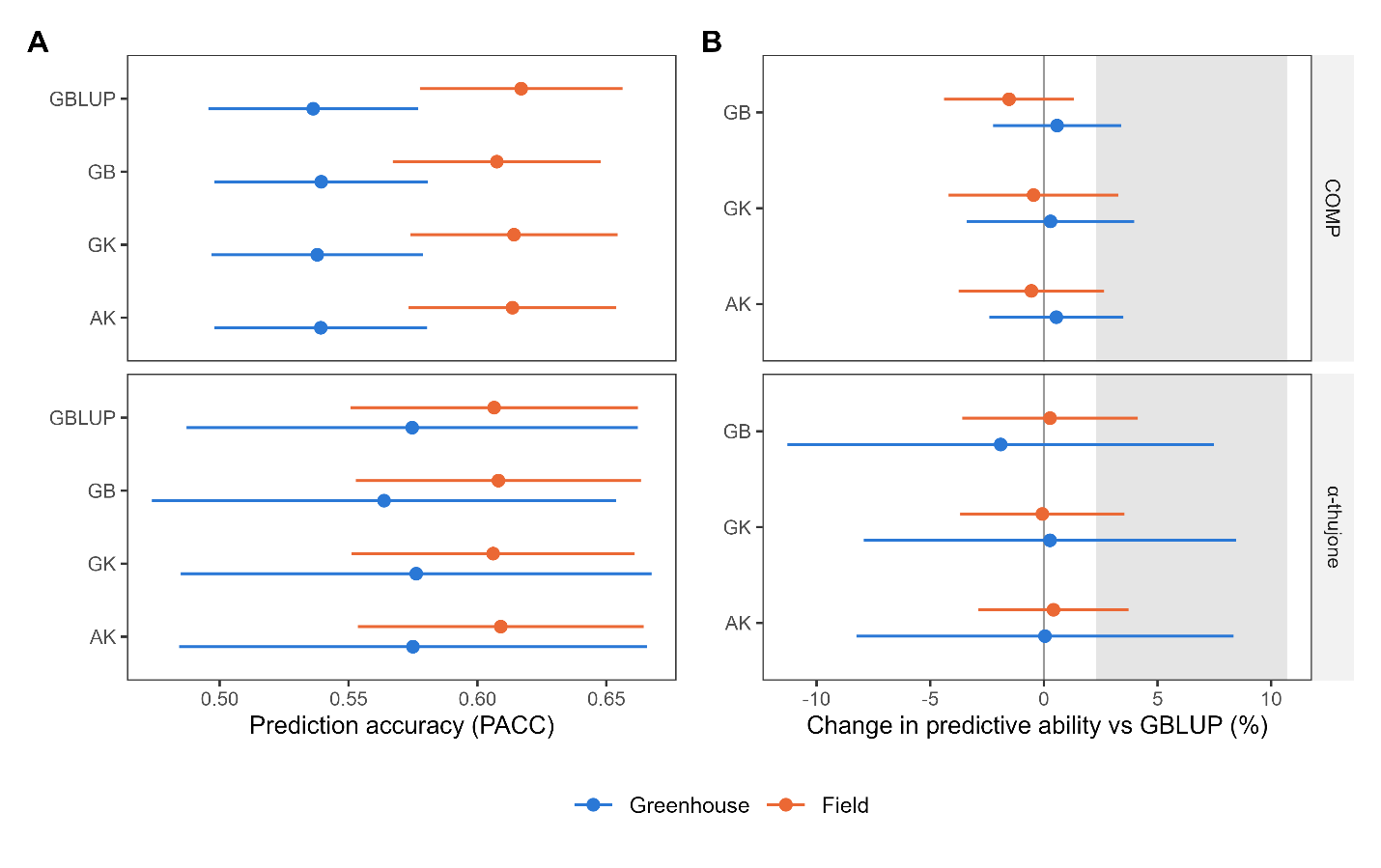

**Figure S7. Non-linear kernels do not improve upon linear models for genomic prediction of COMP and α-thujone.** Prediction accuracy of GBLUP and three kernel models in cross-validation of new genotypes (CV1) for COMP (top) and α-thujone (bottom), in the greenhouse (blue) and the field (orange). (A) Prediction accuracy, PACC = PA / √*h*^2^, where the predictive ability (PA) is the Pearson correlation between the CV prediction and the adjusted phenotype of the test clones and *h*^2^ is the narrow-sense heritability from model (3) (Table 2). Points are means and bars +/- 1 SE over 50 partitions. (B) Change in PA of each kernel relative to GBLUP, paired by partition (the change is the same for PACC). Bars are 95% confidence intervals. The grey band shows the gains of the arc-cosine kernel (AK) over the linear genomic kernel for eight monoterpene traits in white spruce (+2.3% to +10.7%; Cappa *et al.* 2026). In each of the 50 partitions, 103 of the 1,027 genotyped clones with records in both environments were the test set, and both their records were masked. SE = SD × √(1/50 + *n*_test_/*n*_train_) (Nadeau and Bengio 2003), which allows for the overlap of training sets between partitions. GBLUP, two-environment GBLUP in ASReml-R; GB, linear genomic kernel; GK, Gaussian kernel (kernel averaging over six bandwidths, *h* = 0.1-2); AK, arc-cosine kernel (one layer, chosen by marginal likelihood in every partition). GB, GK and AK were fitted in BGGE with a main and an environment-specific kernel. Values are in Table S12.

**Tables**

**Table S1.** Browse model for the Nimpkish trial (model [1]): variance components of the final model (M3)^*^. Trait: cumulative browse score, Br.cum = Br18 + Br19 (2-6; *n* = 4,516 trees).

| **Component** | **Term in the model** | **East site** | **West site** |
| --- | --- | --- | --- |
| Additive genetic variance, σ^2^_A_ | vm(ID, ainv) | 0.131 (0.042) (common to both sites) | |
| Replicate | Rep | 0.042 (0.030) | |
| Independent residual (nugget), σ^2^_e_ | at(Site, ·):units | 0.579 (0.042) | 0.960 (0.054) |
| Spatial residual variance | Site_·!R | 0.355 (0.037) | 0.321 (0.068) |
| AR1 correlation between columns | Site_·!Col!cor | 0.557 (0.054) | 0.831 (0.046) |
| AR1 correlation between rows | Site_·!Row!cor | 0.814 (0.028) | 0.886 (0.037) |
| **Narrow-sense heritability (*h*^2^)^†^** | **σ^2^_A_ / (σ^2^_A_ + σ^2^_e_)** | **0.18 (0.06)** | **0.12 (0.04)** |

Estimates (SE). Tests of the model structure: adding a nugget and an AR1 × AR1 row-column residual per site to the animal model improved the fit (LR = 615.2, df 6, *p* < 2 × 10^-16^), as did a separate nugget per site (final model M3; LR = 39.2, df 1, *p* ≈ 2 × 10^-10^); separate additive genetic variances per site, with a genetic correlation between the sites of *r*_B_ = 0.76 (SE 0.19), did not (LR = 3.61, df 2, *p* = 0.07). LR, likelihood-ratio statistic; *r*_B_, type-B genetic correlation between the two sites.

* Final model M3 (ASReml-R): fixed, stock type + height 2019 + site; random, replicate + vm(ID, ainv) + at(Site):units; residual, dsum(ar1(Col):ar1(Row) | Site). ainv, inverse of the numerator relationship matrix from the pedigree (5,586 entries).

† *h*^2^ = σ^2^_A_ / (σ^2^_A_ + σ^2^_e_), where σ^2^_e_ is the independent (nugget) residual of the site; the spatial residual is not in the denominator. SE by the delta method (vpredict in ASReml-R).

**Table S2.** The ten Nimpkish families selected for the chemistry-browse association study: the five with the highest (Worst) and the five with the lowest (Best) family mean browse breeding value (BV) among the 32 eligible families.

| **Family** | **Parents (♀ × ♂)** | ***F*** | **Rank (of 32)** | **Mean BV (SD)** | **Rel.** | **Trees in trial** | **Trees sampled (retained)** |
| --- | --- | --- | --- | --- | --- | --- | --- |
| *Most browsed (highest breeding values; 'Worst')* | | | | | | | |
| 526 | 1428 × 6 | 0.0 | 1 | +0.340 (0.069) | 0.75 | 49 | 8 (8) |
| 502 | 925 × 1505 | 0.0 | 2 | +0.265 (0.067) | 0.64 | 29 | 8 (7)^*^ |
| 436 | 1022 × 1456 | 0.0 | 3 | +0.233 (0.059) | 0.69 | 30 | 8 (8) |
| 554 | 1480 × 1427 | 0.0 | 4 | +0.217 (0.080) | 0.75 | 49 | 8 (8) |
| 519 | 1411 × 1483 | 0.0 | 5 | +0.135 (0.068) | 0.62 | 23 | 8 (7)^†^ |
| **Subtotal** | | | |  |  | **180** | **40 (38)** |
| *Least browsed (lowest breeding values; 'Best')* | | | | | | | |
| 335 | 1372 × 1372 (self) | 0.5 | 28 | -0.138 (0.051) | 0.88 | 28 | 8 (8) |
| 522 | 1417 × 1425 | 0.0 | 29 | -0.166 (0.060) | 0.82 | 92 | 8 (8) |
| 412 | 671 × 1413 | 0.0 | 30 | -0.247 (0.063) | 0.68 | 28 | 8 (8) |
| 525 | 1426 × 1481 | 0.0 | 31 | -0.286 (0.072) | 0.76 | 50 | 8 (7)^†^ |
| 493 | 1495 × 1495 (self) | 0.5 | 32 | -0.331 (0.051) | 0.89 | 86 | 8 (8) |
| **Subtotal** | | | |  |  | **284** | **40 (39)** |
| **All ten families** | | | |  |  | **464** | **80 (77)** |

Families 335 and 493 are selfs of one parent (*F* = 0.5); the others are full-sib families.

Mean BV (SD), mean (SD) of the tree browse BVs of the family (model [1]; Table S1); Rel., reliability of the family browse value (mid-parent BV), including the prediction error covariance of the two parents (main text, Section 2.8); mean 0.746. Trees sampled (retained), trees sampled for chemistry (trees with chemistry data after quality control).

* One tree had no chemistry data.

† One tree was removed in quality control.

**Table S3.** The 10 candidate compounds: class, Kovats index, identification level and share of the retained mono- and sesquiterpene signal in each population.

| **Compound** | **KI observed (N / F / G)** | **KI lit.** | **ID level** | **Share, % Nimpkish (*n* = 77)** | **Share, % field (*n* = 1,069)** | **Share, % greenhouse (n = 1,096)** |
| --- | --- | --- | --- | --- | --- | --- |
| *Monoterpene hydrocarbons (M^+^ 136)* | | | | | | |
| α-Thujene | 923 / 922 / 921 | 924 | 1 | 0.97 (0.88-1.1) | 1.1 (0.91-1.4) | 0.93 (0.71-1.1) |
| α-Pinene | 930 / 928 / 927 | 932 | 1 | 3.0 (2.7-3.3) | 3.3 (2.7-3.9) | 2.7 (2.3-3.1) |
| Sabinene^*^ | 969 / 966 / 966 | 969 | 1 | 24.5 (20.0-28.8) | 27.1 (21.4-33.3) | 19.0 (14.8-26.2) |
| Myrcene | 988 / 986 / 985 | 988 | 1 | 2.7 (2.3-2.9) | 2.6 (2.2-3.1) | 2.7 (2.3-3.2) |
| Limonene | 1022 / 1024 / 1023 | 1024 | 1 | 0.22 (0.19-0.25) | 0.76 (0.65-0.84) | 0.88 (0.65-1.0) |
| γ-Terpinene | 1055 / 1055 / 1054 | 1054 | 1 | 0.11 (0.093-0.12) | 0.14 (0.10-0.25) | 0.13 (0.072-0.24) |
| Terpinolene | 1082 / 1082 / 1081 | 1086 | 1 | 0.091 (0.067-0.12) | 0.12 (0.093-0.16) | 0.075 (0.045-0.14) |
| *Oxygenated monoterpenes (M^+^ 152)* | | | | | | |
| α-Thujone | 1103 / 1099 / 1100 | 1101 | 1 | 40.1 (33.5-47.5) | 53.1 (44.9-59.6) | 57.9 (49.0-63.5) |
| β-Thujone^*^ | 1114 / 1109 / 1110 | 1112 | 1 | 3.1 (2.4-3.7) | 1.7 (1.4-2.2) | 3.8 (2.8-5.0) |
| *Sesquiterpene hydrocarbon (M^+^ 204)* | | | | | | |
| β-Elemene^*†^ | 1389 / 1384 / 1386 | 1389 | 2 | 1.4 (1.0-1.9) | 1.1 (0.72-1.6) | 0.44 (0.31-0.60) |
| Sum of the 10 candidate compounds (median, % of retained signal) | | | | 79.4 | 92.4 | 89.5 |

KI, Kovats index on DB-5MS in the Nimpkish (N), field (F) and greenhouse (G) peak tables; KI lit., Adams (2007).

ID level, Metabolomics Standards Initiative level 1: KI and spectrum match an authentic standard run in the same laboratory; and 2: putative (KI and spectrum match the literature). M+, molecular ion (*m*/*z*).

Share, peak area as a percentage of all retained peaks (291, 138 and 146 peaks); median (interquartile range) after quality control. Every compound was detected in every sample.

* In COMP: sabinene (+), β-thujone (-) and β-elemene (+).

† Base peak *m/z* 93; also 147, 107 and 81. May include germacrene A rearranged in the hot injector (main text, Section 4.2).

**Table S4.** Association of COMP, total terpenes and the candidate compounds with deer-browse in the Nimpkish population (10 full-sib families, 77 trees), between and within families.

| **Trait** | ***r*, family BV (*p*)^*^** | **Worst - Best, *d* (*p*)^†^** | ***r*, East / West^*^** | ***r*_w_, tree BV (*p*)^‡^** | ***r*_w_, browse score (*p*)^‡^** | ***r*_w_, height growth (*p*)^‡^** | ***r*_w_ if *r*_g_ = 1^§^** |
| --- | --- | --- | --- | --- | --- | --- | --- |
| COMP | -0.53 (0.120) | -1.41 (0.056) | -0.14 / -0.59 | +0.25 (0.023) | +0.13 (0.300) | +0.46 (<0.001) | 0.11 |
| Total terpenes (log) | +0.12 (0.734) | +0.13 (0.841) | -0.21 / +0.29 | +0.03 (0.831) | 0.00 (0.993) | +0.09 (0.481) | — |
| *Candidate compounds (log-share)^¶^* | | | | | | | |
| α-Thujene | +0.07 (0.860) | -0.03 (0.841) | -0.01 / +0.05 | +0.03 (0.830) | +0.23 (0.134) | +0.07 (0.602) | 0.14 |
| α-Pinene | +0.12 (0.754) | +0.24 (1.000) | -0.15 / +0.28 | -0.08 (0.494) | +0.09 (0.541) | -0.01 (0.940) | 0.00 |
| Sabinene | -0.04 (0.916) | -0.18 (1.000) | +0.02 / -0.24 | +0.33 (0.010) | +0.14 (0.189) | +0.52 (<0.001) | 0.17 |
| Myrcene | +0.04 (0.921) | +0.09 (0.841) | -0.20 / +0.24 | -0.12 (0.320) | +0.14 (0.434) | -0.10 (0.333) | 0.11 |
| Limonene | +0.61 (0.056) | +1.28 (0.095) | +0.52 / +0.73 | -0.19 (0.213) | +0.10 (0.568) | -0.29 (0.011) | 0.17 |
| γ-Terpinene | +0.03 (0.939) | -0.22 (0.841) | +0.43 / -0.44 | -0.12 (0.343) | +0.08 (0.593) | -0.10 (0.340) | 0.26 |
| Terpinolene | -0.35 (0.344) | -0.80 (0.421) | +0.06 / -0.56 | +0.10 (0.388) | +0.24 (0.043) | +0.15 (0.248) | 0.16 |
| α-Thujone | -0.11 (0.758) | +0.04 (0.841) | -0.35 / +0.35 | -0.12 (0.304) | +0.01 (0.935) | -0.29 (0.015) | 0.10 |
| β-Thujone | +0.45 (0.191) | +0.75 (0.310) | -0.05 / +0.59 | -0.09 (0.421) | -0.04 (0.806) | -0.19 (0.045) | 0.11 |
| β-Elemene | -0.47 (0.166) | -1.39 (0.032) | -0.39 / -0.32 | +0.16 (0.164) | +0.12 (0.363) | +0.36 (0.006) | 0.21 |

Browse is oriented so that a higher value means more browse, and COMP so that a higher value means less browse. Total terpenes, log of the total retained signal (sum of all retained mono- and sesquiterpene peaks). No browse test was significant after Benjamini-Hochberg correction over the traits (between families, *q* ≥ 0.33; East or West, *q* ≥ 0.23; within families, *q* ≥ 0.12).

* Pearson's *r* between the site-adjusted family means of the trait and of the tree browse breeding values (BV; model [1]); *p* from 100,000 permutations of the 10 families. East / West: *r* between the family means of the trait over the trees of one site and the family BVs of model (1) fitted to that site alone; *p* from 100,000 permutations, ≥ 0.074 except for limonene in the West site (*p* = 0.019).

† Mean of the five Worst minus the five Best families, in pooled SD of the family means; exact two-sided *p* over the 252 splits of the 10 families.

‡ Within-family partial *r* (family and site fixed) between trait and tree browse BV (model [1], adjusted for tree height in 2019), cumulative browse score (Br.cum = Br18 + Br19, not adjusted) or height growth from 2018 to 2019; *p* from 20,000 permutations within family × site. Within families, Br.cum and tree height in 2019 were negatively correlated (*r*_w_ = -0.33, *p* = 0.017).

§ *r*_w_ expected if the additive genetic correlation of the trait with browse were 1: √(*h*^2^_w,trait_ × *h*^2^_w,browse_), with *h*^2^_w_ = ½σ^2^_A_ / within-family variance.

¶ Multivariate tests of the ten compounds together (PERMANOVA on Aitchison distances; sPLS-DA) did not separate the Best and Worst families, or the browsed and unbrowsed trees within families (all *p* ≥ 0.087; Methods S4).

**Table S5.** Screening of the 10 candidate compounds for the panel search: heritability (Q1), direction relative to browse (Q2) and reproducibility across environments (Q3).

| **Compound** | **Q1: *h*^2^ (SE)^*^** | ***h*^2^_LOFO_ (family)^†^** | **Q2: *r*_browse_^‡^** | ***r*_g_ with β-thujone^§^** | **Sign** | **Q3: cross-env. *r*^¶^** | **Result** |
| --- | --- | --- | --- | --- | --- | --- | --- |
| *Monoterpene hydrocarbons* | | | | | | | |
| α-Thujene | 0.35 (0.24) | 0.07 (412) | +0.07 | **-0.17** | + | 0.083 | Panel search |
| α-Pinene | 0.00 (-) | 0.00 (412) | +0.12 | — | none | -0.023 | Out (Q1, Q2, Q3) |
| Sabinene | 0.44 (0.26) | 0.26 (554) | -0.04 | **-0.53** | + | 0.203 | Panel search |
| Myrcene | 0.23 (0.21) | 0.00 (412) | +0.04 | **+0.38** | - | 0.061 | Panel search |
| Limonene | 0.45 (0.26) | 0.12 (554) | **+0.61** | +0.26 | - | 0.005 | Out (Q3) |
| γ-Terpinene | 0.82 (0.30) | 0.67 (502) | +0.03 | **-0.29** | + | 0.044 | Out (Q3) |
| Terpinolene | 0.44 (0.26) | 0.10 (519) | **-0.35** | +0.03 | + | 0.125 | Panel search |
| *Oxygenated monoterpenes* | | | | | | | |
| α-Thujone | 0.18 (0.20) | 0.06 (502) | -0.11 | **+0.49** | - | 0.070 | Panel search |
| β-Thujone | 0.23 (0.21) | 0.04 (412) | **+0.45** | reference | - | 0.368 | Panel search |
| *Sesquiterpene hydrocarbon (putative identity)* | | | | | | | |
| β-Elemene | 0.61 (0.28) | 0.53 (335) | **-0.47** | -0.01 | + | 0.487 | Panel search |

Each trait is the log-share of the compound. Q1 and Q2 (*r*_browse_) use the Nimpkish population (10 full-sib families, 77 trees); Q2 (*r*_g_) and Q3 use the 1,037 training clones measured in both environments.

A compound was included in the panel search if its *h*^2^ ≥ 0.10, it had a sign, and its cross-env. *r* ≥ 0.05 (Table S6).

Bold, the correlation that determines the sign. A ‘+’ sign indicates higher log-share, less browse.

* Pedigree animal model (model [2]). The families come from the two tails of browse, so *h*^2^ can be inflated for compounds that are correlated with browse.

† Lowest *h*^2^ when one family at a time is left out, and the family left out.

‡ Pearson's *r* between the site-adjusted family means and the family browse breeding values (model [1]). Sign is the opposite of *r*_browse_ when |*r*_browse_| ≥ 0.15. Tests: Table S4.

§ Cross-environment genetic correlation with β-thujone (the mean cross-environment Spearman *r* between the compound and β-thujone, divided by the geometric mean of their own cross-environment *r*). Used when |*r*_browse_| < 0.15 and |*r*_g_| ≥ 0.15 (sign = minus the sign of *r*_g_). A ‘-’ indicates it was not estimable.

¶ Spearman's *r* between the field and greenhouse log-shares of the same clones, each centered on run-date mean.

**Table S6.** Panel search: the 15 highest-ranked of the 98 candidate panels of one to four compounds, and the adopted panel (COMP).

| **Rank** | **Panel** | ***h*^2^** | ***h*^2^_LOFO_ (family)** | ***r*_browse_** | **Cross-env *r*** | **Accuracy** | **Wins, %** | **Bootstrap accuracy** |
| --- | --- | --- | --- | --- | --- | --- | --- | --- |
| 1 | β-elemene (+) | 0.614 | 0.525 (335) | -0.47 | 0.487 | 0.506 | 73.3 | 0.500 (0.085-0.645) |
| 2 | β-elemene (+), α-thujene (+), myrcene (-) | 0.471 | 0.387 (522) | -0.38 | 0.304 | 0.343 | 0.4 | 0.347 (0.112-0.447) |
| 3 | α-thujene (+), myrcene (-) | 0.758 | 0.558 (554) | +0.03 | 0.168 | 0.306 | 0.7 | 0.331 (0.000-0.406) |
| 4 | β-thujone (-), sabinene (+), myrcene (-) | 0.458 | 0.320 (554) | -0.21 | 0.285 | 0.302 | 1.3 | 0.328 (0.000-0.459) |
| 5 | β-elemene (+), sabinene (+), myrcene (-) | 0.465 | 0.337 (412) | -0.35 | 0.264 | 0.298 | 0.0 | 0.318 (0.000-0.426) |
| 6 | sabinene (+), α-thujene (+), myrcene (-) | 0.699 | 0.434 (554) | -0.01 | 0.197 | 0.293 | 3.4 | 0.342 (0.000-0.442) |
| 7 | β-thujone (-), sabinene (+), α-thujone (-), myrcene (-) | 0.393 | 0.312 (554) | -0.14 | 0.259 | 0.284 | 0.0 | 0.291 (0.000-0.397) |
| 8 | β-elemene (+), myrcene (-) | 0.557 | 0.229 (412) | -0.37 | 0.332 | 0.276 | 7.2 | 0.386 (0.000-0.566) |
| 9 | sabinene (+), myrcene (-) | 0.618 | 0.382 (554) | -0.05 | 0.198 | 0.275 | 1.8 | 0.324 (0.000-0.433) |
| 10 | β-elemene (+), α-thujone (-), myrcene (-) | 0.428 | 0.274 (412) | -0.24 | 0.257 | 0.265 | 0.0 | 0.299 (0.000-0.443) |
| 11 | sabinene (+), α-thujone (-), myrcene (-) | 0.487 | 0.385 (525) | +0.01 | 0.164 | 0.252 | 0.0 | 0.264 (0.000-0.342) |
| 12 | sabinene (+), α-thujene (+), α-thujone (-), myrcene (-) | 0.529 | 0.401 (522) | +0.03 | 0.152 | 0.247 | 0.0 | 0.262 (0.000-0.349) |
| 13 | β-thujone (-), sabinene (+), α-thujene (+), myrcene (-) | 0.510 | 0.216 (554) | -0.18 | 0.281 | 0.246 | 5.4 | 0.352 (0.000-0.484) |
| 14 | β-thujone (-), sabinene (+) | 0.406 | 0.168 (554) | -0.28 | 0.352 | 0.243 | 6.4 | 0.346 (0.000-0.493) |
| 15 | β-elemene (+), sabinene (+), α-thujone (-), myrcene (-) | 0.408 | 0.308 (436) | -0.22 | 0.191 | 0.242 | 0.0 | 0.254 (0.000-0.345) |
| *Adopted panel (COMP)^*^* | | | | | | | | |
| 25 | β-elemene (+), β-thujone (-), sabinene (+) | 0.231 | 0.120 (436) | -0.53 | 0.334 | 0.200 | — | — |

Panels were formed from the seven compounds that passed the screen (Table S5); the panel score is the mean of the sign-weighted *z*-scores of the log-shares. Seven panels with |*r*_browse_| above the threshold √(Rel × 0.746) were excluded (main text, Section 2.8).

*h*^2^, from model (2) in the Nimpkish population (10 full-sib families, 77 trees); *h*^2^_LOFO_, the lowest *h*^2^ with one family left out (family ID). *r*_browse_, Pearson's *r* between the family means of the panel score and the family browse breeding values. Cross-env *r*, Spearman's *r* between the field and greenhouse scores of the 1,037 clones. Accuracy = √(*h*^2^_LOFO_ × cross-env *r*), the ranking criterion.

Wins and bootstrap accuracy, from 2,000 resamples of the 10 families: the percentage of resamples in which the panel ranked first among these 15, and the median accuracy.

* Rank 25 of 91; |*r*_browse_| = 0.53 is below its threshold (0.61). Adopted because it keeps the sabinene-β-thujone contrast of the thujone pathway and does not depend on β-elemene alone (main text, Section 2.8). Not in the bootstrap.

**Table S7.** Two-environment GBLUP (model [3]) of COMP and α-thujone: variance components, heritability (*h*^2^), type-B genetic correlation (*r*_B_) and tests of the random terms.

| **Component** | **COMP** | ***p*** | **α-Thujone^*^** | ***p*** |
| --- | --- | --- | --- | --- |
| *Greenhouse* | | | | |
| Additive genetic variance (σ^2^_A_) | 0.0907 (0.0129) |  | 1.047 (0.317) |  |
| Run date | 0.1315 (0.0310) | < 0.001 | 4.138 (0.999) | < 0.001 |
| Section | 0.0049 (0.0044) | 0.003 | 0.140 (0.144) | 0.026 |
| Collection bag | 0.0008 (0.0016) | 0.271 | 0.453 (0.266) | < 0.001 |
| Residual (σ^2^_e_) | 0.1029 (0.0097) |  | 6.035 (0.382) |  |
| *h*^2^ | 0.468 (0.054) |  | 0.148 (0.044) |  |
| *Field* | | | | |
| Additive genetic variance (σ^2^_A_) | 0.1479 (0.0210) |  | 2.542 (0.676) |  |
| Run date | 0.0718 (0.0181) | < 0.001 | 5.314 (1.261) | < 0.001 |
| Bed | 0.0029 (0.0041) | 0.139 | 0.363 (0.346) | 0.004 |
| Residual (σ^2^_e_) | 0.1943 (0.0166) |  | 8.848 (0.678) |  |
| *h*^2^ | 0.432 (0.051) |  | 0.223 (0.056) |  |
| *Between environments* | | | | |
| Additive genetic covariance | 0.0941 (0.0101) |  | 0.860 (0.262) |  |
| Type-B genetic correlation (*r*_B_) | 0.813 (0.051) | < 0.001^†^ | 0.527 (0.146) | < 0.001^†^ |
| Records, greenhouse / field | 1,084 / 1,059 |  | 1,084 / 1,059 |  |

Estimates (SE) from REML (ASReml-R). Fixed effects: population and field column (linear). Random effects: the additive genetic effect (unstructured across the two environments), run date, greenhouse section and collection bag, and field bed; one residual variance per environment.

*h*^2^ = σ^2^_A_ / (σ^2^_A_ + σ^2^_e_). *p*, likelihood-ratio test with and without the term (boundary test, ½*P*(χ^2^_1_ > *D*)). Terms with *p* > 0.05 were kept, because one model was used for all traits and each term was significant for at least one trait.

* Variances and covariance × 10^6^ (α-thujone, IBB-normalized amount / 10^5^).

† Test of *r*_B_ = 0 (χ^2^_1_); the test of *r*_B_ = 1 is in Table 2.

A clone effect common to both environments had variance 0.019 (0.012) for COMP (*p* = 0.054; not included in final model). The field position of the donor ramet did not predict the greenhouse value of COMP (*p* ≥ 0.35).

**Table S8.** Value of the greenhouse records for COMP and α-thujone: accuracy of the clone GEBVs, predictive ability for new genotypes (CV1) and field response to selection on greenhouse records.

|  | **COMP** | **α-Thujone** |
| --- | --- | --- |
| *Accuracy of clone GEBVs (model [3])^*^* | | |
| Field GEBV, records of both environments | 0.81 | 0.66 |
| Field GEBV, field records only | 0.76 | 0.64 |
| Greenhouse GEBV, records of both environments | 0.81 | 0.61 |
| Greenhouse GEBV, greenhouse records only | 0.78 | 0.58 |
| *Predictive ability for new genotypes (CV1), field values^†^* | | |
| Trained on both environments | 0.41 (0.03) | 0.29 (0.03) |
| Trained on the field only | 0.39 (0.03) | 0.29 (0.03) |
| Trained on the greenhouse only | 0.27 (0.03) | 0.15 (0.03) |
| CV2: greenhouse record of the test clone kept | 0.49 (0.03) | 0.30 (0.03) |
| *Predictive ability for new genotypes (CV1), greenhouse values^†^* | | |
| Trained on both environments | 0.37 (0.03) | 0.22 (0.03) |
| Trained on the greenhouse only | 0.35 (0.03) | 0.22 (0.03) |
| Trained on the field only | 0.25 (0.02) | 0.12 (0.03) |
| CV2: field record of the test clone kept | 0.46 (0.03) | 0.24 (0.03) |
| *Field response to selection on greenhouse records, % of the direct field response^‡^* | | |
| Expected, *r*_B_ × (*h*_gh_ / *h*_f_) | 85 | 43 |
| Phenotypic selection of clones, top 5% | 75 (43 to 100) | 40 (-15 to 94) |
| Phenotypic selection of clones, top 10% | 77 (53 to 103) | 48 (5 to 97) |
| Phenotypic selection of clones, top 20% | 88 (70 to 108) | 75 (32 to 111) |
| Genomic selection of new genotypes, top 5% | 63 (49 to 80) | 51 (29 to 76) |
| Genomic selection of new genotypes, top 10% | 66 (56 to 76) | 37 (20 to 57) |
| Genomic selection of new genotypes, top 20% | 59 (51 to 68) | 44 (31 to 56) |

* Mean accuracy of the GEBVs of the 1,116 genotyped clones, √(1 - PEV / (*G*_ii_σ^2^_A_)), from model (3) with variance components fixed at the REML estimates of Table S7, with the records of both environments (as in Table 2) or of one environment.

† Mean PA (corrected SE) over the 50 CV1 partitions of Table 3. GBLUP of the adjusted phenotypes with the variance components fixed at the full-data estimates. CV2: the test clone keeps its record in the other environment (Burgueño *et al.* 2012).

‡ Expected ratio of the correlated to the direct response, with *h*^2^ and *r*_B_ of Table 2 (Falconer and Mackay 1996).

Phenotypic: the 1,027 clones with records in both environments, ranked on their greenhouse record; mean field record of the selected clones relative to *h*^2^_f_ × *S*_f_ of direct selection on the field record (95% bootstrap CI).

Genomic: mean held-out field record of the top CV1 test clones ranked by a model trained on greenhouse records only, relative to a model trained on field records only (95% bootstrap CI over partitions).

**Table S9.** Selection criteria and predicted genetic gains under optimal contribution selection in the target population (2,966 seedlings), and the 2020 operational selection.

| **Criterion** | **Trees (families)** | **HT15** | **COMP** | **TWE** | **α-Thujone^‡^** | **Total monoterpenes (%)^¶^** |
| --- | --- | --- | --- | --- | --- | --- |
| *Single traits* | | | | | | |
| COMP | 148 (74) | 0.04 (+1.0 cm) | 2.01 | 0.02 (+0.3%) | -0.80 | -0.4 |
| HT15 | 205 (82) | 1.35 (+29.8 cm) | 0.10 | 0.09 (+1.7%) | -0.15 | +0.8 |
| TWE^*^ | 182 (78) | 0.04 (+0.9 cm) | 0.07 | 1.70 (+35.5%) | 0.01 | -0.9 |
| *Indices of HT15 and COMP* | | | | | | |
| COMP + HT15 | 164 (79) | 0.81 (+17.8 cm) | 1.67 | 0.01 (+0.1%) | -0.78 | -0.5 |
| COMP + 2 × HT15 | 166 (84) | 1.10 (+24.4 cm) | 1.25 | 0.06 (+1.2%) | -0.63 | -0.3 |
| 2 × COMP + HT15 | 152 (71) | 0.48 (+10.6 cm) | 1.91 | -0.01 (-0.2%) | -0.83 | -0.4 |
| *Indices of HT15, COMP and TWE (HCW)^†^* | | | | | | |
| HCW 3:1:1 | 192 (83) | 1.15 (+25.4 cm) | 0.91 | 0.64 (+12.1%) | -0.44 | +0.1 |
| HCW 2:1:1 | 179 (79) | 1.00 (+22.1 cm) | 1.11 | 0.80 (+15.4%) | -0.51 | +0.1 |
| HCW 2:1:2 | 177 (77) | 0.80 (+17.8 cm) | 0.88 | 1.23 (+24.6%) | -0.38 | 0.0 |
| HCW 2:2:1 | 160 (77) | 0.77 (+17.1 cm) | 1.55 | 0.61 (+11.6%) | -0.71 | -0.1 |
| *HCW indices with no loss of α-thujone^§^* | | | | | | |
| HCW 3:1:1 | 174 (82) | 1.16 (+25.7 cm) | 0.64 | 0.69 (+13.2%) | 0.00 | +1.5 |
| HCW 2:1:1 | 170 (78) | 1.01 (+22.4 cm) | 0.83 | 0.87 (+16.8%) | 0.00 | +1.5 |
| HCW 2:1:2 | 181 (79) | 0.80 (+17.7 cm) | 0.66 | 1.27 (+25.6%) | 0.00 | +1.0 |
| HCW 2:2:1 | 150 (75) | 0.79 (+17.4 cm) | 1.26 | 0.69 (+13.2%) | 0.00 | +1.5 |
| *2020 operational selection* | | | | | | |
| 2020 deployed set^‖^ | 119 (63) | 0.59 (+13.0 cm) | 0.18 | 0.80 (+15.5%) | 0.16 | +21.5 |

Optimal contributions from optiSel (genomic *N*_s_ 60.0; Methods S6). Indices are weighted sums of the GEBVs standardized across the 2,966 target seedlings; COMP and α-thujone GEBVs are the means of the greenhouse and field GEBVs.

Trees, seedlings with a contribution > 0.001 (families). Gain, contribution-weighted mean GEBV minus the target mean, in SD of the target GEBVs (HT15 also in cm; TWE also in %).

* TWE, total wood extractives.

† Weights of HT15 : COMP : TWE.

‡ Constrained in the indices marked §. Not included in indices.

§ Mean α-thujone GEBV of the selected seedlings at or above the target mean (R in Figure 5).

¶ Change in % of the training mean, with the GEBVs and method of the 2020 selection (Gamal El-Dien *et al.* 2024). Not included in indices.

‖ The 119 seedlings deployed in 2020, selected with OPSEL on two indices of height, total foliar monoterpenes and TWE (Gamal El-Dien *et al.* 2024); equal contributions, genomic *N*_s_ 57.5.

**Table S10.** Optimal contribution selection in the target population with genomic (optiSel) and pedigree (OPSEL) coancestry.

| **Criterion** | **Trees (families)** | | | **Genomic *N*_s_** | | **Pedigree *N*_s_** | | **Shared contribution, trees / families (%)** |
| --- | --- | --- | --- | --- | --- | --- | --- | --- |
|  | **optiSel** | **OPSEL** | **OPSEL rounded^*^** | **optiSel** | **OPSEL** | **optiSel** | **OPSEL** |  |
| *Single traits* | | | | | | | | |
| COMP | 148 (74) | 104 (61) | 64 (46) | 60.0 | 40.1 | 30.6 | 30.0 | 71 / 79 |
| HT15 | 205 (82) | 132 (67) | 83 (55) | 60.0 | 31.9 | 26.4 | 30.0 | 56 / 66 |
| *Indices of HT15 and COMP* | | | | | | | | |
| COMP + HT15 | 164 (79) | 110 (67) | 73 (55) | 60.0 | 33.8 | 29.4 | 30.0 | 63 / 74 |
| COMP + 2 × HT15 | 166 (84) | 125 (67) | 82 (54) | 60.0 | 33.1 | 28.3 | 30.0 | 60 / 69 |
| 2 × COMP + HT15 | 152 (71) | 113 (66) | 66 (51) | 60.0 | 36.3 | 30.1 | 30.0 | 68 / 77 |
| *Indices of HT15, COMP and TWE (HCW)* | | | | | | | | |
| HCW 3:1:1 | 192 (83) | 144 (76) | 74 (48) | 60.0 | 33.5 | 27.2 | 30.0 | 57 / 67 |
| HCW 2:1:1 | 179 (79) | 131 (73) | 78 (55) | 60.0 | 34.1 | 27.5 | 30.0 | 59 / 68 |
| HCW 2:1:2 | 177 (77) | 131 (69) | 81 (55) | 60.0 | 37.0 | 27.2 | 30.0 | 60 / 69 |
| HCW 2:2:1 | 160 (77) | 113 (67) | 82 (50) | 60.0 | 33.8 | 28.8 | 30.0 | 62 / 71 |

*N*_s_, status number of the selected group, from the genomic (K = G/2; optiSel) or the pedigree (OPSEL) coancestry. Shared contribution, the sum of the smaller of the two contributions over trees (or families).

* OPSEL solution rounded to whole numbers.

**Table S11.** Genetic correlations (*r*_g_) of COMP and α-thujone with growth and wood traits.

| **Partner trait** | ***h*^2^ of partner (ortets)** | ***r*_g_, greenhouse** | ***r*_g_, field** |
| --- | --- | --- | --- |
| *COMP* | | | |
| Height at age 15 (HT15) | 0.17 (0.04) | 0.03 (0.12) | -0.04 (0.13) |
| Diameter at age 15 (DBH15) | 0.13 (0.04) | 0.04 (0.14) | -0.03 (0.14) |
| Total wood extractives^*^ | 0.24 (0.05) | -0.02 (0.11) | 0.13 (0.11) |
| *α-Thujone* | | | |
| Height at age 15 (HT15) | 0.17 (0.04) | -0.14 (0.16) | 0.12 (0.14) |
| Diameter at age 15 (DBH15) | 0.13 (0.04) | -0.06 (0.18) | 0.17 (0.16) |
| Total wood extractives^*^ | 0.24 (0.05) | 0.19 (0.15) | -0.07 (0.13) |

Estimates (SE) from bivariate GBLUP models (ASReml-R), one for each chemistry trait, environment and partner trait. The chemistry trait had the design terms of model (3); the partner traits were measured on the ortets of the original progeny trial (1,492 or 1,504 ortets; site fixed, replicate and set random; main text, Section 2.10). The residual covariance was fixed at 0, because the traits were measured on different plants.

Among the ortets, the genetic correlation of total wood extractives with HT15 was 0.02 (0.17).

* Natural log of the heartwood concentration in the ortets at age 18 (µg g^-1^ conditioned wood weight; plicatin as peak-area ratio g^-1^) (Gamal El-Dien *et al.* 2022). Total wood extractives, the sum of the four thujaplicins and of the lignans plicatic acid and plicatin (Gamal El-Dien *et al.* 2024).

**Table S12.** Predictive ability (PA) and prediction accuracy (PACC, PACC_LR_) of GBLUP and three kernel models for COMP and α-thujone in cross-validation of new genotypes (CV1). Means (SE) over 50 partitions.

| **Model^*^** | **PA^†^** | **PACC^‡^** | **PACC_LR_^§^** | **ΔPACC (*p*)^¶^** |
| --- | --- | --- | --- | --- |
| *COMP, greenhouse* | | | | |
| GBLUP | 0.367 (0.028) | 0.536 (0.041) | 0.542 (0.013) | — |
| GB | 0.369 (0.028) | 0.539 (0.041) | 0.436 (0.012) | +0.003 (0.68) |
| GK | 0.368 (0.028) | 0.538 (0.041) | 0.397 (0.011) | +0.002 (0.87) |
| AK | 0.369 (0.028) | 0.539 (0.041) | 0.414 (0.012) | +0.003 (0.71) |
| *COMP, field* | | | | |
| GBLUP | 0.406 (0.026) | 0.617 (0.039) | 0.603 (0.011) | — |
| GB | 0.399 (0.027) | 0.608 (0.040) | 0.604 (0.013) | -0.009 (0.29) |
| GK | 0.404 (0.026) | 0.614 (0.040) | 0.566 (0.013) | -0.003 (0.81) |
| AK | 0.403 (0.026) | 0.614 (0.040) | 0.582 (0.013) | -0.003 (0.73) |
| *α-Thujone, greenhouse* | | | | |
| GBLUP | 0.221 (0.034) | 0.575 (0.088) | 0.520 (0.013) | — |
| GB | 0.217 (0.035) | 0.564 (0.090) | 0.366 (0.010) | -0.011 (0.69) |
| GK | 0.222 (0.035) | 0.576 (0.091) | 0.324 (0.010) | +0.002 (0.95) |
| AK | 0.221 (0.035) | 0.575 (0.091) | 0.341 (0.010) | 0.000 (0.99) |
| *α-Thujone, field* | | | | |
| GBLUP | 0.286 (0.026) | 0.606 (0.056) | 0.578 (0.011) | — |
| GB | 0.287 (0.026) | 0.608 (0.055) | 0.519 (0.011) | +0.002 (0.89) |
| GK | 0.286 (0.026) | 0.606 (0.055) | 0.477 (0.011) | 0.000 (0.97) |
| AK | 0.288 (0.026) | 0.609 (0.055) | 0.493 (0.011) | +0.003 (0.80) |

In each partition, 103 of the 1,027 genotyped clones with records in both environments were the test set (both records masked). SE = SD × √(1/50 + *n*_test_/*n*_train_) (Nadeau and Bengio 2003).

* GBLUP, model (3) in ASReml-R; GB, GK and AK, linear genomic, Gaussian and arc-cosine kernel models, fitted in BGGE (Methods S5).

† Pearson correlation between the CV prediction and the adjusted phenotype of the test clones.

‡ PA / √*h*^2^, with *h*^2^ from Table 2.

§ √[cov(*û*_p_, *û*_w_) / σ^2^_A_] (Legarra and Reverter 2018), from the partial-data and whole-data predictions of the test clones. GK and AK were lower than GB in every trait and environment (by 0.02-0.04; all *p* < 0.001).

¶ Kernel minus GBLUP, paired by partition; corrected resampled *t*-test (Nadeau and Bengio 2003).

**Datasets**

**Data S1. Selected seedlings and family menu of the 14 selection criteria.**

README: content of the dataset and column definitions.

Selected trees: for each criterion (Table S9) and program (optiSel and GOCSMA for all criteria; OPSEL and OPSEL rounded for the 10 criteria without the α-thujone restriction), the target seedlings with a contribution above 0.001, with their family, parents, contribution and GEBVs.

Family menu: for each full-sib family selected by at least one criterion (optiSel), the number of target seedlings, the mean GEBVs, and the contribution and number of selected seedlings under each criterion.
